# Dynamic predator phenotypes shape predator-prey interactions in microbial communities

**DOI:** 10.64898/2026.11.29.770060

**Authors:** Maroš Pleška

**Affiliations:** The Rockefeller University, New York, NY, USA; New York Genome Center, New York, NY, USA; Wissenschaftskolleg zu Berlin, Berlin, Germany

## Abstract

Predator-prey interactions arise from encounters between individuals whose morphology and behavior vary over time and across the population. How phenotypic variability shapes these interactions has been difficult to study directly because phenotypic traits, individual encounters, and community dynamics can rarely be observed together in the same system. Here, we achieve this by following closed replicate communities of the phenotypically plastic ciliate predator *Tetrahymena vorax* together with its prey *Tetrahymena thermophila* at sub-second resolution continuously over several days. By tracking hundreds of individuals across thousands of predation events, we quantify each individual’s morphology and swimming behavior over time, while recording every predator-prey encounter together with its outcome. We find that the predator’s ability to capture prey is predicted by its size, shape, and speed, which together define a composite trait we term predation propensity. Rather than remaining stable within individuals, predation propensity varies over timescales from minutes following predation, through hours during a predator’s lifetime, to days as prey populations grow and collapse. We show that predators with higher average predation propensity consume more prey and divide faster as a result, establishing a direct link between phenotypic variation, predation, and growth. Individual-level measurements of interaction parameters reconstruct the observed community-level predation and growth rates, revealing that predator-prey interactions emerge from and vary with the changing phenotypes of individuals.

## INTRODUCTION

Predation structures communities in nearly every ecosystem on Earth^1–3^. Every predator-prey interaction, whether a lion chasing a gazelle or a ciliate approaching another cell, begins as an encounter between two individuals that ends in capture or escape. The aggregate outcomes of these individual encounters give rise to community dynamics that are often described by a small number of parameters. These include the attack rate, which quantifies how readily predators capture prey, and the conversion efficiency, which quantifies how much captured prey contributes to predator growth. In classical predator-prey models, these parameters are treated as constant both across individuals and over time^4^. Yet individual predators and prey differ substantially in body size, morphology, physiology, and behavior, and their phenotypic traits can themselves change as organisms develop or respond to changing environments^5–9^. Interaction parameters, and consequently community dynamics, should therefore reflect the phenotypes present within the community and shift as the phenotypic distributions change, whether through genetic turnover or phenotypic plasticity^10–12^. However, individual phenotypes and community dynamics are rarely resolved within the same experimental system, limiting our ability to determine how variation among individuals shapes predator-prey interactions.

Because of their small size, short generation times, and experimental tractability, microbial communities have long served as models for the theory of predator-prey interactions, ranging from the first controlled measurements of predator and prey abundances in experimental microcosms^13^, through chaos in microbial food webs^14^, to strongly reproducible dynamics of closed ecosystems^15,16^. Even in microbial communities, however, existing approaches impose a tradeoff between observing the behavior of individuals and following community dynamics. Community-scale studies follow changes in composition over days to weeks but sample at intervals of minutes to hours, which is too coarse to identify individual encounters or quantify behavior^15,16^. Individual-scale studies, by contrast, resolve how organisms behave and interact but have typically been limited to a small number of individuals observed over several hours at most, leaving the community-scale consequences of the observed variation unresolved^17–19^.

Combining continuous individual-level imaging with long-term observation, we introduce event-resolved tracking as an approach that follows hundreds of individuals at sub-second resolution over multiple days. We apply it to a predator-prey system in which phenotypic plasticity determines the ability to capture prey, providing a direct test of how individual-level variation shapes interaction parameters and community dynamics. As the predator, we use the ciliate *Tetrahymena vorax*, which exhibits a striking form of inducible phenotypic plasticity^20–23^. In the presence of prey, *T. vorax* is classically described as switching between two discrete forms: a small (∼50 µm) saprophytic microstome that feeds on dissolved organic nutrients and a predatory macrostome roughly threefold longer (∼150 µm) that engulfs other cells whole. As prey, we use the congeneric ciliate *T. thermophila*, which grows on the same dissolved nutrients as the microstome and is large enough to be tracked alongside *T. vorax*. By tracking individual predators and prey through thousands of division and predation events, we assess how phenotypic variation is structured across individuals and timescales, how it affects predation, and to what extent individual-level measurements can reconstruct community-level interaction rates.

## RESULTS

### Event-resolved tracking captures predator-prey interactions at the individual level

To link the individual and community scales in a predator-prey system, we confined communities of freely swimming *T. vorax* and *T. thermophila* within circular microfluidic chambers (8 mm diameter; **Figure S1A**) and imaged them continuously under transmitted light for five days at sub-second resolution (12 Hz). Three custom-built microscopes operated in parallel, each capturing one full chamber in a single frame, so that every cell was identifiable in every image. *T. thermophila* prey, saprophytic *T. vorax* microstomes, and predatory *T. vorax* macrostomes differed clearly in size and shape and were classified reliably (**Figure 1A**; **Figure S1B**). Sub-second imaging enabled continuous tracking of every cell throughout each experiment (**Figure 1B**; **Movie 1**). Brief gaps, typically caused by occlusion by other cells or the chamber wall, accounted for less than 1% of the total tracking time (**Figure S1C**).

**Figure 1:**
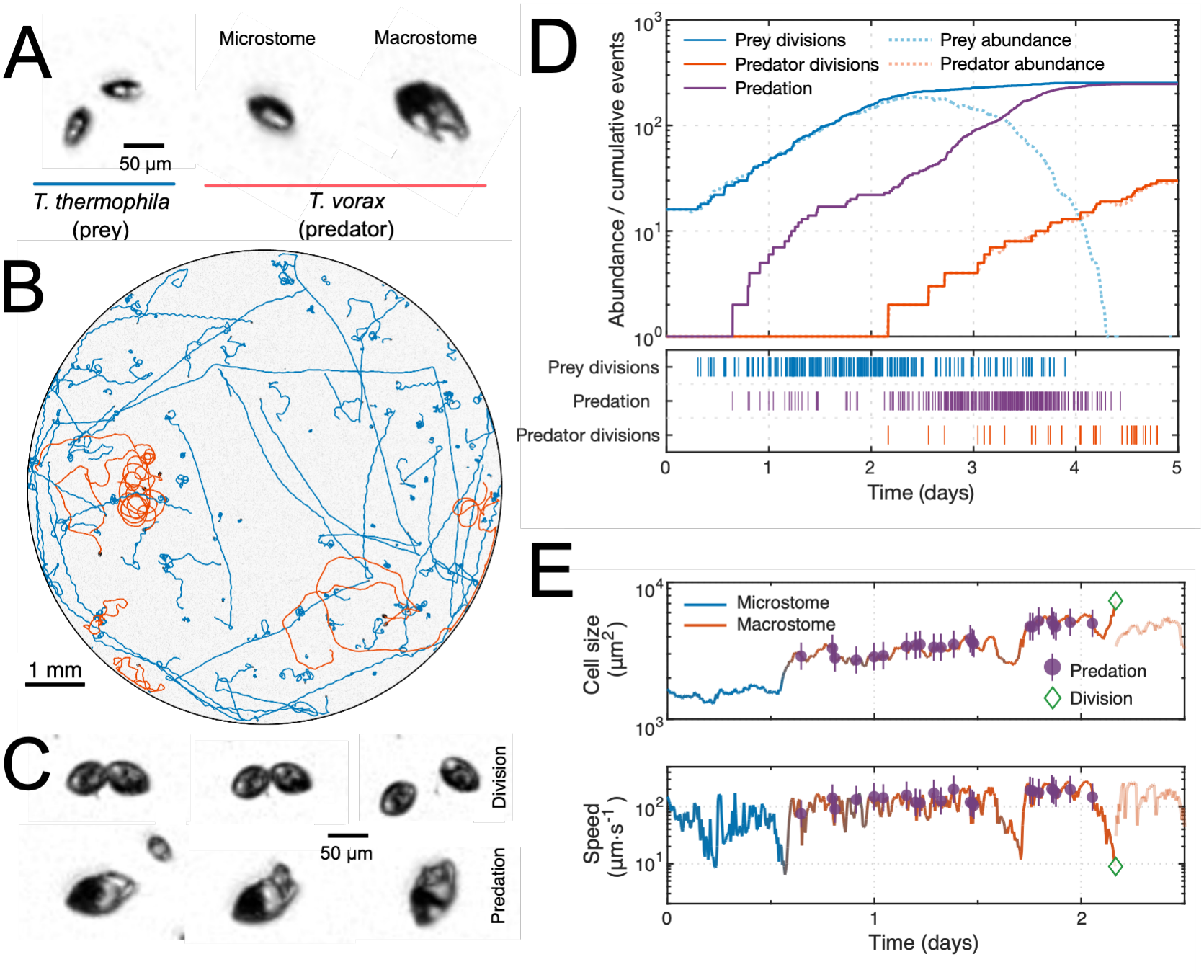
Event-resolved tracking of closed predator-prey communities. **(A) Micrographs of representative morphologies:** Two *T. thermophila* prey (left), a *T. vorax* microstome (middle), and a *T. vorax* macrostome (right). The micrographs were cropped from video recordings after background subtraction. Scale bar (50 µm) applies to all panels. **(B) Representative trajectories within the community:** The displayed trajectories capture a one-minute interval in a single replicate recording (**Movie 1**). Distinct blue and orange tracks correspond to different *T. thermophila* and *T. vorax* individuals, respectively. Scale bar is 1 mm. **(C) Micrographs of representative events:** The two rows of images capture *T. vorax* division (top) and predation (bottom) events. Images are approximately 0.25 s (three frames) apart. Scale bar (50 µm) applies to all panels. **(D) Abundance time series and event dynamics in a representative replicate:** Dotted lines show measured abundances of *T. thermophila* (blue) and *T. vorax* (orange). Solid lines show cumulative counts of prey divisions (blue, offset by initial prey abundance), predation events (purple, offset by one), and predator divisions (orange, offset by initial predator abundance). The raster strip below the main panel indicates the timing of each event. Abundance time series were smoothed by convolution with a Gaussian kernel (*σ* = 12 min) on a log(1 + *N*) scale and back-transformed. **(E) Phenotypic dynamics of a representative *T. vorax* predator:** Cell size (top) and speed (bottom) of the founding predator in the replicate shown in (D), followed throughout the cell cycle, with one daughter shown in a paler shade. Line color indicates the microstome (blue) and macrostome (orange) morphotypes. Purple circles and the green diamond mark predation and division, respectively.

To support community growth, each chamber was prefilled with sterile organic medium and sealed from the outside environment, allowing only gas and thermal exchange. Experiments were performed at two nutrient concentrations. The low-nutrient condition (0.25 g/L peptone) served as the primary condition and accounted for most replicates (*n* = 12), whereas the high-nutrient condition (0.5 g/L peptone, *n* = 4) was used primarily to test the generality of the findings. Because cells could neither leave nor enter the chamber, changes in population composition could be traced to discrete demographic events (**Figure 1C**), with prey divisions, predation, and predator divisions following a characteristic sequence of prey expansion, predation onset, and predator proliferation (**Figure 1D**). Due to the relatively large size of both species, predation and division events were detected with high accuracy. Cumulative event sums closely matched observed abundance changes over discrete time intervals, indicating that few events were missed (**Figure S1D**), and manual review of randomly sampled events estimated the false-positive detection rate at ∼5% (**Figure S1E**).

Beyond division and predation events, continuous tracking also yielded a time-resolved record of each cell’s morphology and swimming behavior. As an example, a single *T. vorax* cell undergoing the microstome-to-macrostome switch showed a rapid increase in cell size, followed by a series of predation events and, ultimately, cell division (**Figure 1E**). Analogous complete lifetime records were reconstructed for every predator. Because *T. thermophila* prey were more abundant and less morphologically distinctive than *T. vorax* (**Figure S1F**), individual prey identities could be tracked only over shorter intervals. These intervals were sufficient for event detection and trait estimation, but not for complete lifetime reconstruction. Nevertheless, the data collected across two conditions and 16 replicate communities yielded hundreds of tracked individuals, thousands of division and predation events, and more than twelve cumulative cell-years of observation (**Table 1**). Each experiment thus yields a continuous record of a community’s history in which individual phenotypes, encounters, and abundances are observed together, allowing community-level changes to be traced back to the individuals and interactions that produced them.

**Table 1:** Summary of the event-resolved dataset. Total experiment time denotes the cumulative duration of imaging across replicates. Total cell-time is the cumulative observation time of all individuals. Single-species control experiments are not included in the summary.

|  | **Low-nutrient condition** | **High-nutrient condition** |
|---|---|---|
| Replicate communities | 12 | 4 |
| Total experiment time | 60 days | 20 days |
| Division events (Prey) | 2,040 | 533 |
| Division events (Predator) | 201 | 122 |
| Predation events | 2,089 | 516 |
| Total cell-time (Prey) | 8.62 years | 2.06 years |
| Total cell-time (Predator) | 0.90 years | 0.65 years |

### Prey collapse and predator growth are driven by predation

Each replicate experiment was initiated by seeding the circular chamber with a small founding population (5–20 individuals) of *T. thermophila* prey and a single *T. vorax* microstome (3–4 predators in the high-nutrient condition). Predator and prey abundances then followed qualitatively reproducible trajectories across replicates. Prey expanded over the first day, peaked at approximately 100 individuals per chamber near day two, and collapsed to fewer than ten prey per chamber by day five. In ten of the twelve low-nutrient replicates, the prey went extinct by this time point (**Figure 2A**). Predator abundances rose after the prey peak, increasing with a two-day lag and reaching approximately 20 individuals per chamber (**Figure 2A**). The morphotype composition of the predator population tracked prey abundance, with predatory macrostomes first appearing around day one and dominating the communities by day two. Microstomes partially recovered after the prey were depleted (**Figure 2B**; **Figure S2A**), consistent with the previously described reversible plasticity of *T. vorax*^24^.

**Figure 2:**
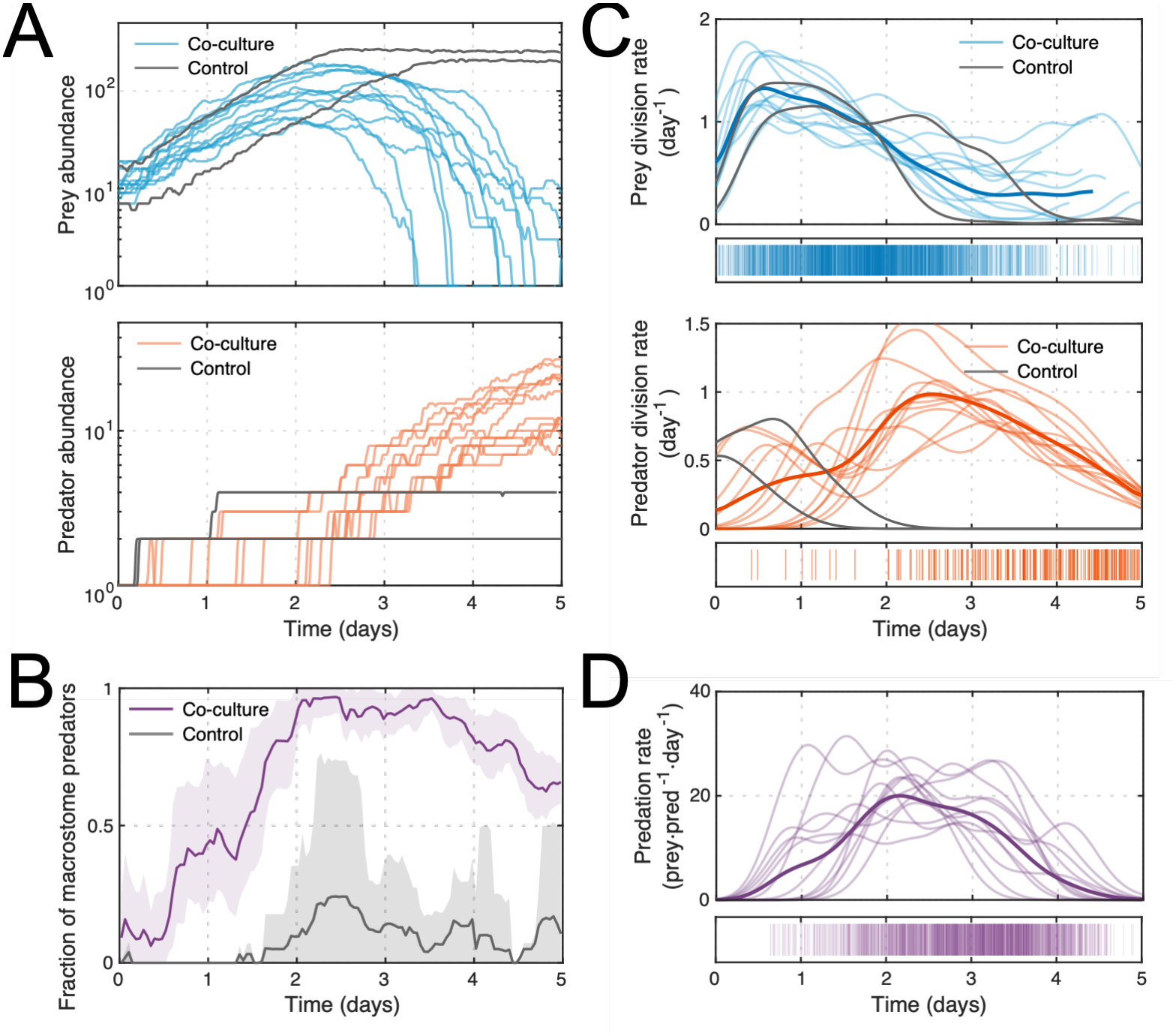
Abundance trajectories and per-capita rates across replicate predator-prey communities. **(A) Abundance dynamics in the low-nutrient condition:** Colored lines show prey (top, blue) and predator (bottom, orange) abundance time series in co-culture replicates (*n* = 12). Gray lines show single-species controls (*n* = 2 per species). Time series were smoothed by convolution with a Gaussian kernel (*σ* = 12 min) on a log(1 + *N*) scale and back-transformed. **(B) Fraction of predators that are macrostomes over time:** The solid purple line shows the pooled fraction across replicate experiments in the low-nutrient condition (*n* = 12). Shaded regions denote 95% confidence intervals obtained by replicate bootstrapping. Because *T. vorax* abundances were low in single-species controls (gray), macrostome fractions for control experiments were computed by pooling data from low- and high-nutrient conditions (*n* = 2 + 2). **(C) Per-capita division rates:** Per-capita division rates of prey (top, blue) and predators (bottom, orange), calculated as a kernel density estimate of division event rate divided by Gaussian kernel-smoothed abundance (*σ* = 6 h for prey divisions and 12 h for predator divisions). Pale colored lines show individual replicates. Bold colored lines show the pooled estimate across replicates. Gray lines show single-species controls. Raster strips beneath each panel display pooled division events (*n* = 12 replicates with 2,040 prey divisions and 201 predator divisions). **(D) Per-capita predation rates:** Per-predator predation rates were calculated as the kernel density estimate of the predation event rate divided by the predator abundance (*σ* = 6 h). Pale lines show individual replicates. Bold line shows the pooled estimate. The raster strip shows pooled predation events across all replicates (*n* = 12 replicates with 2,089 predation events).

Single-species controls confirmed that the prey collapse and predator expansion observed in co-cultures were driven by predator-prey interactions rather than intrinsic population instability. In the absence of predators, the prey expanded to approximately 250 individuals and remained stable thereafter (**Figure 2A**), whereas in the absence of prey, predators survived the full five-day period but divided no more than twice. Though macrostome formation still occurred at a low rate without prey, it was strongly suppressed relative to co-cultures (**Figure 2B**), confirming that prey drives both predator growth and the morphotype switch^23^. The same qualitative sequence of prey expansion, morphotype switching, predation onset, and predator growth was also observed under a second, high-nutrient condition (**Figure S2B**). In both conditions, the per-capita division rate of *T. thermophila* prey declined as prey biomass accumulated, consistent with progressive resource depletion. This decline was similar in co-cultures and prey-only controls (**Figure 2C; Figure S2C**), with no detectable additional suppression of prey division by *T. vorax*. Thus, *T. vorax* reduced prey abundance primarily through consumption.

Because every division and predation event was resolved, the division and predation rates could be measured directly as time-resolved series rather than inferred from changes in abundance (**Figure 2C**; **Figure 2D**). On average, each of the twelve low-nutrient replicates contained ∼170 prey divisions, 174 predation events, and 17 predator divisions. The per-capita prey division rate peaked first at roughly 1.5 divisions per day, before declining at a rate approximately matched by prey-only controls. The per-capita predator division rate peaked about two days later at one division per day, which stood in contrast to predator-only controls, where growth was limited to at most two divisions within the first day before stalling. The shift from prey to predator growth in co-cultures coincided with an increase in the predation rate, which reached ∼20 prey captured per predator per day near the end of day two (**Figure 2D**). Consistent with predation being the primary cause of prey collapse, spontaneous prey death was rare, with fewer than ten *T. thermophila* lysis events observed across all low-nutrient replicates. Other demographic events such as predator cannibalism or spontaneous predator death were not detected (**Figure S2D**).

In summary, replicate communities followed a reproducible trajectory of expansion and collapse, in which prey were removed by consumption and converted into predator growth. Because nearly every division and predation event was resolved, the per-capita predation and division rates underlying this trajectory could be measured directly rather than inferred from abundance changes. These rates are the community-level quantities that the following sections trace back to the phenotypes of individuals.

### Morphology and swimming behavior of individual predators shape predation

For each individual in every frame, we measured four traits: cell size and eccentricity, describing morphology, together with swimming speed and angular velocity, describing swimming behavior. These are a minimal set recoverable from brightfield images, with each trait capturing a known source of heterogeneity: size and eccentricity track the microstome-macrostome transformation^20,21^, while speed and angular velocity are standard descriptors of swimming behavior in predator-prey interactions^25,26^. Frame-level trait values were averaged within two-minute segments to suppress noise, while preserving biologically meaningful dynamics. Pairwise correlations among the four traits ranged from negligible to moderate (|*r*| ≤ 0.62; **Figure S3A**).

Predator and prey occupied distinct regions of the morphological space, with predators fourfold larger than prey (median cell size ∼4.4 × 10^3^ vs ∼1.1 × 10^3^ µm^2^ for *T. vorax* and *T. thermophila*, respectively; **Figure 3A**). Predators also swam roughly twice as fast (median speed ∼79 vs ∼37 µm·s^-1^), often with a distinctive circling pattern (**Figure 3B**). Among predators, cell size and eccentricity were bimodally distributed, with the two modes corresponding to the microstome and macrostome morphotypes (**Figure 3A**; **Figure 3B**). Kinematic traits were unimodal and overlapped between morphotypes (**Figure S3B**). Overlaying the phenotypes observed immediately prior to predation onto the trait space revealed a clear predator-prey asymmetry (**Figure 3A**). Successful predators were concentrated among larger macrostomes, consistent with macrostomes being required for predation. Predation events also clustered among faster-swimming predators, indicating that both morphology and kinematic behavior of the predator determine prey capture. By contrast, phenotypes of the captured prey spanned the full range of the prey trait space (**Figure 3A**), pointing to largely indiscriminate feeding.

**Figure 3:**
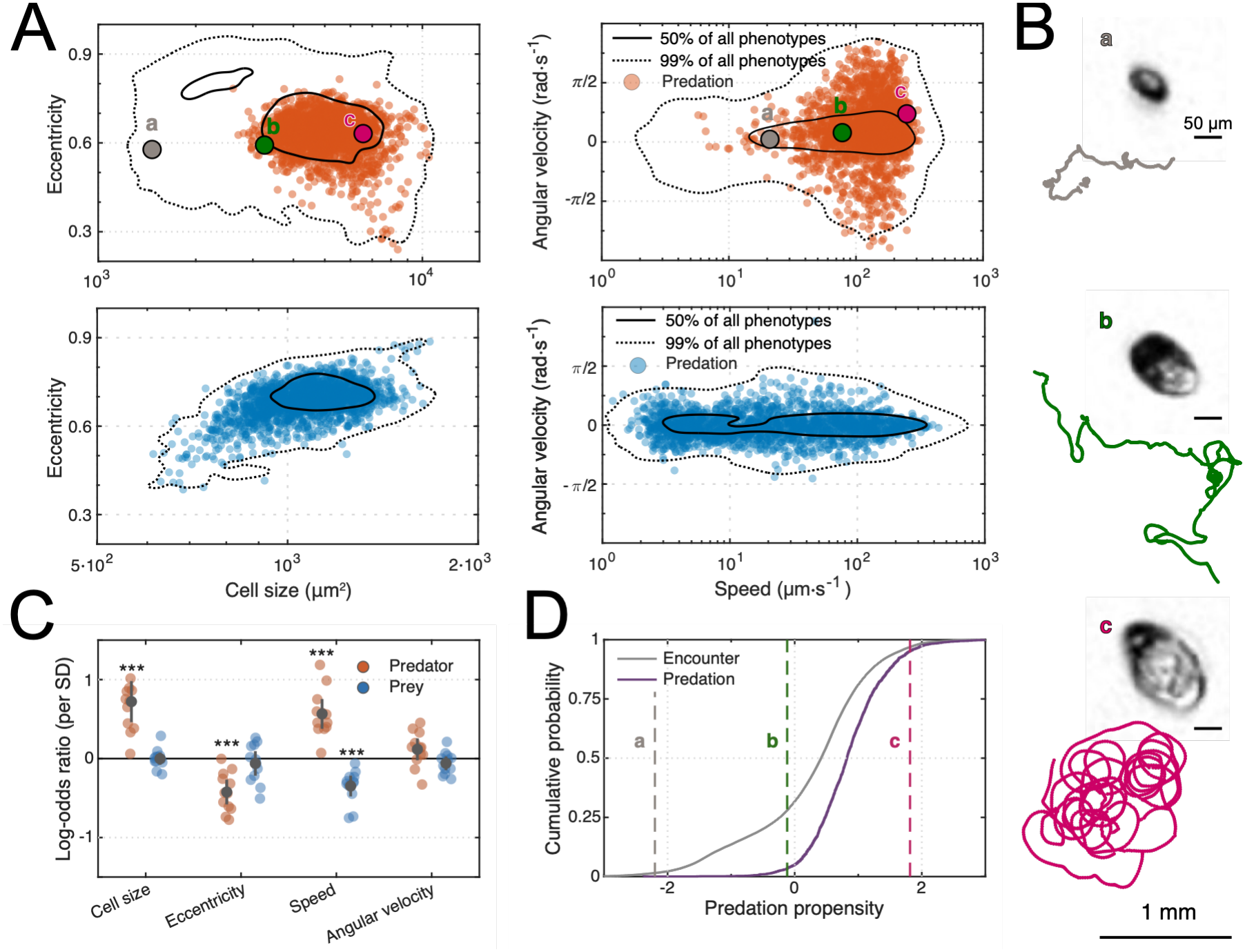
Phenotypic traits and their relation to predation propensity. **(A) Joint morphological and kinematic trait distributions:** Eccentricity against cell size (left column) and angular velocity against swimming speed (right column), for *T. vorax* (predator, top row) and *T. thermophila* (prey, bottom row). Solid and dotted contours enclose 50% and 99% of a kernel density estimated from a random subsample of 20,000 two-minute segments, drawn from ∼2.4×10^5^ predator and ∼2.2×10^6^ prey segments across *n* = 12 replicates. Colored points (orange in predator panels, blue in prey panels) mark two-minute segments ending in predation (1,933 predator and 1,842 prey segments, from 2,089 predation events). Segments in which fewer than half of the frames were in the chamber bulk were omitted. Markers labeled a-c indicate representative *T. vorax* predators shown in (B). **(B) Representative micrographs and swimming trajectories:** Background-subtracted, cropped micrographs and 2-D trajectories for the three representative *T. vorax* predators marked in (A). Scale bars are 50 µm for micrographs and 1 mm for trajectories. **(C) Trait effects on capture efficiency:** Logistic-regression coefficients for predator (orange) and prey (blue) traits as predictors of prey capture. Coefficients were estimated per replicate. Predator and prey traits were standardized using globally pooled means and standard deviations. Colored points show per-replicate estimates. Dark points show across-replicate means and 95% CIs. Asterisks denote significance of a one-sample *t*-test (*** *p* < 0.001). **(D) Cumulative distribution of the predation propensity:** Empirical cumulative distribution functions of the predation propensity evaluated at encounters that did not result in capture (gray, *n* = 4 × 10^5^) and at encounters that resulted in predation (purple, *n* = 2,089). Vertical dashed lines mark the predation propensity of the representative predators shown in (A, B).

Long-term tracking also resolved unsuccessful encounters, defined here as predator-prey approaches within 100 µm that did not lead to capture. The relative motion of predator and prey as a function of their separation showed no net approach bias, indicating that encounters were largely random (**Figure S3C**). At separations shorter than one cell length, predator and prey tended to move apart rapidly, reflecting unsuccessful encounters in which the prey actively swam away after contact (**Movie 2**). Three additional observations supported random encounters: pre-encounter phenotypes spanned the full trait space (**Figure S3D**), encounter frequency scaled linearly with abundance (**Figure S3E**), and encounters were distributed uniformly throughout the chamber bulk, with only a slight overrepresentation near the chamber wall (**Figure S3F**).

To quantify how each trait contributed to capture, we fitted a logistic regression model in which encounter outcome was the response and predator and prey traits were the predictors. On the predator side, larger size, lower eccentricity, and higher speed each independently raised capture probability, whereas angular velocity had no detectable effect (**Figure 3C**). On the prey side, only reduced speed was associated with elevated vulnerability. Predator traits accordingly explained approximately 3.5 times as much deviance as prey traits (**Figure S3G**). Comparable trait coefficients were estimated in the high-nutrient condition (**Figure S3H**), indicating generality.

Because predation depended jointly on several predator traits, we combined them into a single composite trait, which we term predation propensity. Predation propensity is defined as the linear combination of a predator’s standardized traits weighted by the across-replicate mean coefficients from the predator-only logistic regression (**Figure 3C**). It equals zero for a predator with the mean phenotype, and each one-unit increase corresponds to a one-unit increase in the log-odds of capture. By construction, successful predation events were enriched among predators with high predation propensity (**Figure 3D**). Importantly, unlike capture outcomes, which are observed only at encounters, predation propensity can be measured continuously for every predator, even in the absence of prey. We therefore use it in the following analyses as the key variable linking phenotype to community dynamics.

### Predation propensity varies across individuals and over time

Having established predation propensity as a continuous measure of ability to capture prey, we next asked how it varied over predators’ lifetimes. Following a representative predator lineage throughout the five-day experiment revealed phenotypic dynamics at three nested timescales: gradual shifts over days, systematic changes over hours across the cell cycle, and transient fluctuations over minutes around each predation event (**Figure 4A; Figure S4A**).

**Figure 4:**
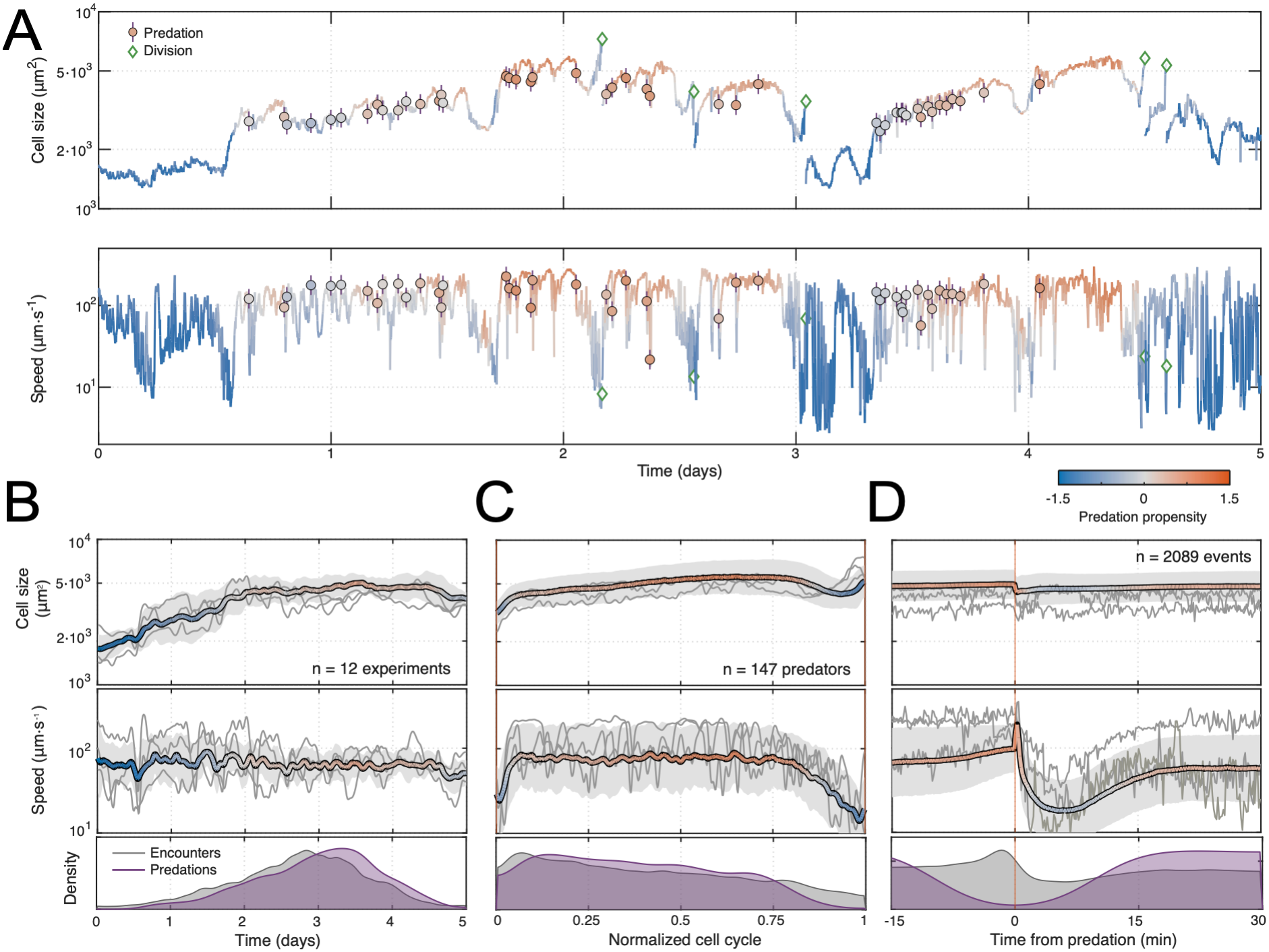
Predation propensity across timescales. **(A) Representative predator lineage over five days:** Cell size (top) and speed (bottom). Trace color encodes predation propensity. Filled circles mark predation events, colored by the predation propensity at the moment of capture. Green diamonds mark cell divisions. The time series is shown at two-minute segment resolution. **(B) Community-scale dynamics:** Mean cell size (top) and speed (middle) over the five-day experiment, computed in ∼14-minute bins (500 bins across five days) and averaged across replicates. Each replicate trajectory was smoothed with a Gaussian kernel (*σ* ≈ 0.5 h) before averaging. The trace color encodes mean predation propensity. The gray band shows ±1 SD across replicates. Gray lines show three representative replicates. The bottom strip shows kernel density estimates of predation events (purple) and encounters (gray) pooled across all replicates. **(C) Lifetime-scale dynamics:** Cell size (top) and speed (middle) along the normalized cell cycle (0=birth, 1=division), averaged across the *n* = 147 predators born as macrostomes whose complete cell cycle, from birth to division, was observed. Each trace was Gaussian-smoothed (*σ* ≈ 0.4% of the cycle) before averaging. Gray lines show three representative predators. Gray band shows ±1 SD across predators. Trace color and bottom strip as in (B). **(D) Event-scale dynamics:** Cell size (top) and speed (middle) in a peri-event window around predation events, averaged across events. Each peri-event trace was Gaussian-smoothed (*σ* ≈ 1 s) before averaging. Pale gray lines show three representative events. Gray band shows ±1 SD across events. Trace color and bottom strip as in (B).

Over the longest timescale of several days, mean cell size increased as the population shifted from microstomes to macrostomes while mean swimming speed remained approximately constant (**Figure 4B**). The other morphological trait, eccentricity, mirrored the temporal trend in cell size, whereas angular velocity, like swimming speed, showed no clear trend (**Figure S4B**). Encounter and predation densities both peaked near day three, consistent with their dependence on predator and prey abundance. Over the same period, mean predation propensity shifted from low to high, indicating a pronounced phenotypic change at the slowest of the three timescales.

At the intermediate timescale of the cell cycle, trait dynamics depended on morphotype at birth. Predators born as microstomes that subsequently transformed into macrostomes first shrank and became nearly immobile, then expanded, with all four measured traits changing over approximately two hours (**Figure S4C; Figure S4D**). Predation began only after the predators had acquired the larger, rounder phenotype associated with high predation propensity. By contrast, predators born as macrostomes, which comprised most of the dataset, grew steadily and generally maintained a constant swimming speed, except for two brief episodes: one immediately after birth, and one toward the end of the cell cycle. During this second period, predators ceased to ingest prey and stopped swimming, transiently decreasing the predation propensity (**Figure 4C; Figure S4E**). Interestingly, birth morphotype was associated with maternal feeding history. Mothers of macrostomes had consumed a median of twelve prey over their lifetimes, whereas mothers of microstomes had consumed a median of two (**Figure S4F**). A mother’s capture history thus predicted her daughter’s phenotype, suggesting that feeding success may carry across division.

At the shortest timescale, aligning each predator’s trait time series to predation events revealed a stereotyped behavioral sequence unfolding over minutes (**Figure 4D**). Immediately after prey capture, swimming speed spiked briefly (**Movie 3**) before decreasing sharply as predators entered a refractory period lasting approximately 15-20 minutes. During this period, they remained nearly immobile and captured no additional prey. Cell size and eccentricity changed only weakly over the same interval (**Figure 4D; Figure S4G**), indicating that the transient decline in predation propensity was driven primarily by swimming behavior. Although pre-capture propensity varied across individuals, recovery toward its pre-capture value occurred over a relatively consistent interval, with a median of 18 minutes and an interquartile range of 5 minutes (**Figure S4H**). Consistent with this refractory period, short inter-predation intervals were underrepresented (**Figure S4I**). Each capture was therefore followed by an approximately fixed interval during which the predator adopted a low-propensity phenotype and could not capture another prey. This post-capture refractory period provides an individual-level measure of handling time, a key parameter determining how predation saturates with increasing prey abundance.

Together, these results show that predation propensity is not a constant property of individuals but instead continually varies across three nested timescales. Indeed, only ∼38% of the variance in predation propensity was attributable to differences between individuals, with the remaining ∼62% reflecting within-individual temporal variation (**Figure S4J**).

### Predation links phenotypic variation to reproductive rate

To ask whether phenotypic variation translated into differences in individual outcomes, we followed every predator from birth to division and linked mothers to daughters, recovering complete lineages within each replicate (**Figure 5A**). Across the twelve low-nutrient replicates, predation was highly skewed: 50% of predators captured no prey, while the top 10% accounted for 40% of all captures and consumed an average of 22 prey each. Among predators that did consume prey, the median number of captures was nine (**Figure S5A**). Interdivision time was similarly variable, with the fastest predators dividing in under six hours, whereas the slowest did not divide for more than two days. Among predators that did divide within the five-day observation window, the median interdivision time was 19 hours (**Figure S5B**).

**Figure 5:**
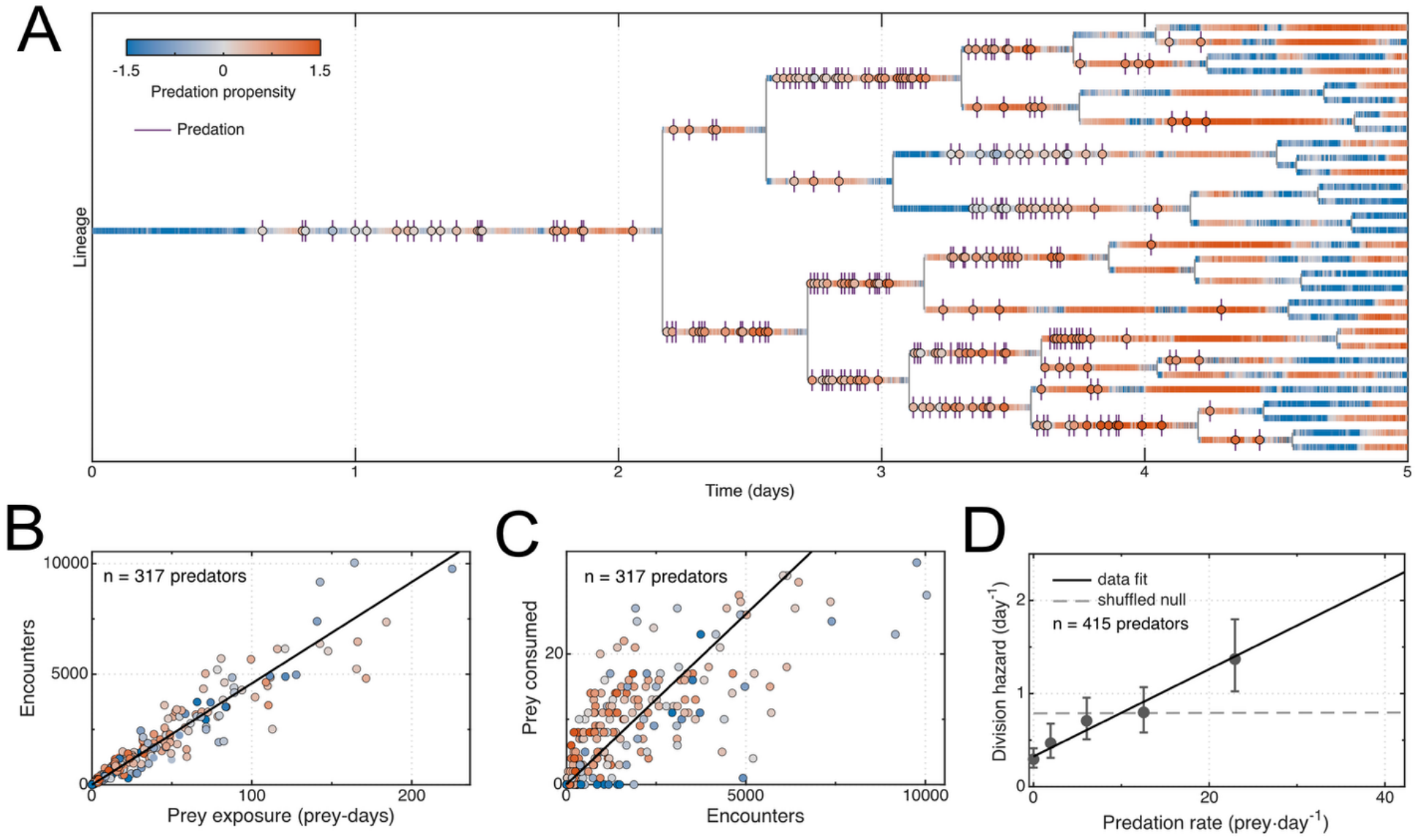
Lifetime prey capture and division across individual predators. **(A) Predator lineage tree from a single replicate:** Horizontal branches trace the lifetime of each predator. Vertical connectors link mother and daughter cells at division events. Branch color encodes the per-segment predation propensity. Purple ticks mark predation events, each carrying a filled circle colored by the predation propensity at that moment. **(B) Lifetime encounters vs cumulative prey exposure:** Each point is one predator, colored by its mean predation propensity across the lifetime. Only predators with non-zero exposure are included. The black line is the Poisson encounter-rate fit corresponding to *γ* ≈ 48 encounters·prey^-1^·day^-1^. **(C) Lifetime prey captured vs encounters:** Each point is one predator, colored by its mean predation propensity. Only predators with non-zero exposure are included. The black line is the Poisson capture-per-encounter fit, giving an average capture efficiency of *c* ≈ 0.5% per encounter. **(D) Division hazard vs lifetime predation rate:** Points show binned division hazards (division events per total cell-time at risk in the bin) with Poisson 95% confidence intervals. The black line is the additive-hazard model *λ* = *λ*₀ + *ε* · *N*_Cap_/*L*, where *N*_Cap_/*L* is the lifetime predation rate, i.e., the number of captured prey *N*_Cap_, divided by the time at risk *L*. The parameters *λ*₀ and *ε* were estimated from all *n* = 415 predators pooled across replicates by identity-link Poisson regression of the division outcome on *L* and *N*_Cap_ without intercept (Methods). The fit is not to the binned points. Predators with no exposure are included here but excluded from B and C, hence the different sample size. The dashed line is a label-shuffled null in which prey consumption is permuted across individuals, breaking the predation-division link.

The observed variation in lifetime prey capture could reflect differences in opportunity rather than in capture efficiency. Longer-lived predators and those experiencing greater prey abundance during their lifetimes are expected to encounter and therefore capture more prey even at constant predation propensity. By counting encounters as well as captures, individual-level tracking allowed us to measure opportunity and capture efficiency separately. Across lifetimes, the total number of encounters increased linearly with cumulative prey exposure, at approximately 48 encounters per prey·day (**Figure 5B**), and this rate did not show a strong association with predation propensity (per-replicate *t*-test, *p* = 0.09).

Captures accumulated linearly with encounters, at an average capture efficiency of *c* = 0.5% per encounter (**Figure 5C**). In this step, however, adding predation propensity to the per-encounter capture model explained an additional 12% of the deviance in prey-capture count (per-replicate *t*-test, *p* = 2 × 10^-4^). Importantly, predation propensity captured this effect better than the binary microstome-macrostome classification. In separate models, predation propensity and morphotype explained 12% and 9% of the deviance, respectively. In the joint model, predation propensity remained significantly associated with capture (*p* = 6 × 10^-9^), whereas morphotype did not (*p* = 0.38; **Figure S5C**). Thus, predation propensity captured functionally relevant variation in capture ability within morphotypes rather than simply recapitulating the microstome-macrostome distinction.

Full lifetime tracking further linked prey capture to reproduction. In a time-to-division analysis accounting for predators not observed to divide, the fraction dividing increased from approximately 40% among predators that captured no prey to approximately 85% among those that captured one to eight prey, reaching nearly 100% among predators that captured nine or more (**Figure S5D**). To quantify this relationship, we modeled division hazard as a function of lifetime predation rate. The dependence was linear, with each additional prey captured per day associated with a 0.046 day^-1^ increase in division hazard (**Figure 5D**). The fitted baseline of 0.31 day^-1^ indicated substantial growth even in the absence of prey capture. While some of this growth reflected saprophytic feeding of microstomes on dissolved nutrients, division among non-feeding predators was also associated with maternal feeding history. Among these non-feeding predators, the probability of completing the cell cycle during the observation window increased from 10% among offspring of mothers that captured no prey to nearly 50% among offspring of mothers that captured nine or more (**Figure S5E**).

Together, these results reveal a direct connection between phenotype and fitness. Predators with higher predation propensity captured more prey, and those that captured more prey divided in shorter time. Phenotypic variation therefore translates into differences in fitness through its effect on predation.

### Individual-level parameters reconstruct community-level predation and growth rates

At the community level, predator-prey dynamics are commonly summarized by two relationships: the *functional response*, which describes how predation rate changes with prey abundance, and the *numerical response*, which describes how predator growth changes with prey consumption. In the absence of individual-level data, these responses are quantified from the top down by fitting population-level rates to infer parameters such as attack rate, handling time, and conversion efficiency^4,27,28^. By continuously resolving every encounter, predation event, and predator division, we could instead measure these parameters directly at the individual level and ask whether they were sufficient to reconstruct the population-level responses from the bottom up.

First, the predation rate followed a saturating (Type II) functional response, *q̂*(*N*_Prey_) = *a* · *N*_Prey_/(1 + *a* · *h* · *N*_Prey_), in which predation rate *q̂* increased with prey abundance *N*_Prey_ but saturated as predators spent more time handling prey (**Figure 6A**). Here, the average attack rate *a* (0.24 prey^-1^·day^-1^) is the product of the encounter rate *γ* (∼48 encounters per prey·day; **Figure 5B**) and the average per-encounter capture efficiency *c* (∼0.5%; **Figure 5C**), whereas the handling time *h* (18 min) is the post-capture recovery time of predation propensity (**Figure S4H; Figure S4I**). The Type II response explained 64% of the observed variation, as compared to a simple linear (Type I) response, *q̂*(*N*_Prey_) = *a* · *N*_Prey_, which explained 43%. Accounting for individual differences by allowing each predator to have its own attack rate according to its predation propensity increased the explained variance to 72%. Predator phenotype therefore entered the functional response through both parameters: the post-capture refractory period set the handling time, while slower shifts in mean predation propensity altered the attack rate.

**Figure 6:**
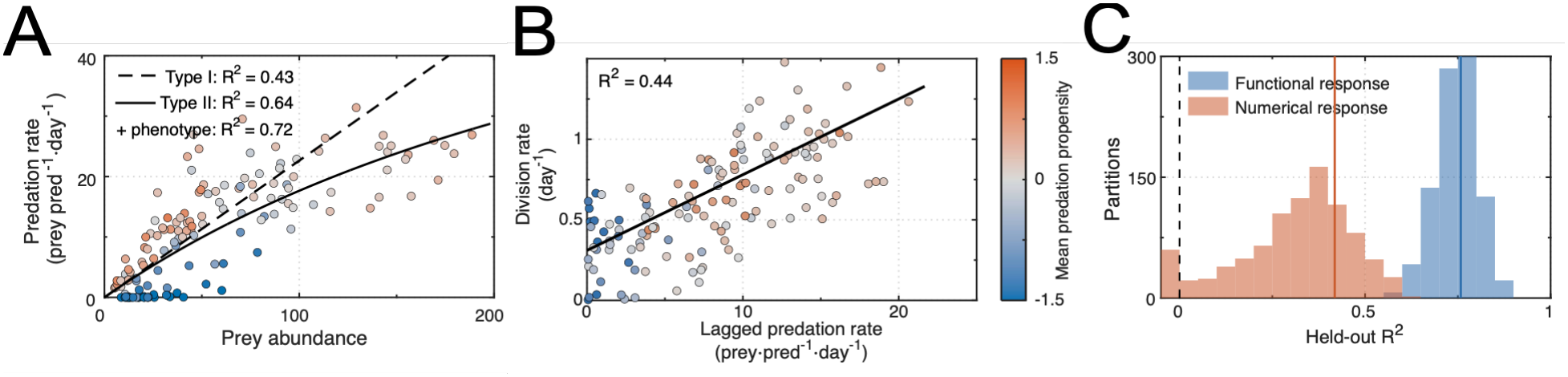
Reconstructing dynamic predator-prey interactions from individual phenotypes. **(A) Functional response (per-predator predation rate vs prey abundance):** Each point is one time window from one replicate, colored by the population-mean predation propensity. The dashed gray line is the Type I functional response, *q̂* = *a* · *N*_Prey_, and the solid black line is the Type II response incorporating handling time, *q̂* = *a* · *N*_Prey_/(1 + *a* · *h* · *N*_Prey_). A phenotype-dependent Type II response allowed attack rate to vary among individual predators according to their predation propensity, with predictions averaged within each time window (Methods). High-propensity windows (orange) tended to lie above the constant-rate Type II response, whereas low-propensity windows (blue) tended to lie below it. **(B) Numerical response relating the per-capita predator division rate to the lagged per-capita predation rate:** Each point represents one time window from one replicate and is colored by the mean predation propensity within that window. The solid black line shows the linear response, *ĝ* = *g*₀ + *ε* · *q_τ_*, where *q_τ_* is the predation rate delayed by *τ*, *g*_0_ is the baseline division rate in the absence of prey capture, and *ε* is the per-prey conversion efficiency. **(C) Out-of-sample validation:** Distributions of held-out *R*^2^ values for the functional (blue) and numerical (orange) responses across all 924 balanced partitions of the twelve replicates into six training and six held-out replicates. For each partition, every parameter is re-estimated from the six training replicates alone and used to predict the responses in the six held-out replicates, with no refitting to the test data. The leftmost bin pools partitions with negative *R*^2^. Vertical lines give the all-replicate *R*^2^ values calculated using the same preprocessing and parameter-estimation pipeline as in the cross-validation.

Second, the predator division rate *ĝ* followed a linear numerical response, *ĝ*(*q_τ_*) = *g*₀ + *ε* · *q_τ_*, where *q_τ_* = *q*(*t* − *τ*) is the per-capita predation rate lagged by the conversion delay *τ*. The baseline division rate *g*₀ (0.31 day^-1^) is growth in the absence of prey capture, the conversion efficiency *ε* (0.046 prey^-1^) quantifies the average per-prey contribution to the division hazard (**Figure 5D**), and the conversion delay *τ* (12 h) is the median interval from predation to predator division (**Figure 4C**). These individually measured parameters accounted for 44% of the observed variation in predator division rate (**Figure 6B**). Predation propensity explained none of the remaining variation, suggesting that phenotype affects division only through how many prey a predator catches, not how efficiently it converts them into growth. Instead, some of this variation may reflect the cost of morphological remodeling, as predators undergoing the microstome-to-macrostome transformation took longer to divide than those that retained their birth morphotype (**Figure S6A**; **Movie 4**).

To test whether the bottom-up reconstruction generalized across communities, we used parameters estimated from six replicates to reconstruct both responses in the remaining six. Parameter estimates were stable across subsets, remaining centered on the full-dataset estimates, with interquartile ranges typically within approximately 20% of those values (**Figure S6B**). The functional-response reconstruction yielded consistently high held-out *R*^2^ values, whereas the numerical-response reconstruction showed lower and more variable predictive accuracy (**Figure 6C**). Encounter and capture were therefore reproducible across replicates, whereas the relationship between prey capture and predator division was less consistent, indicating a dependence on processes not captured by the simple linear numerical response. These results show that the parameters of classical predator-prey theory, treated as constants when fitted from the top down, can be measured as dynamic properties of individuals whose phenotypes continuously change.

## DISCUSSION

Predator-prey dynamics emerge from interactions among individuals, yet the effect of phenotypic variation on these dynamics remains difficult to resolve. Theoretical studies predict that intraspecific phenotypic variation can qualitatively alter predator-prey dynamics by shifting equilibrium abundances, modulating the stability and structure of population cycles, as well as changing the coexistence conditions^11,12,29–31^. At the same time, phenotypic variation that could provide the substrate for such effects has been characterized extensively at the level of individual organisms. Indeed, a large body of literature focused on animal personality and behavioral individuality has documented persistent phenotypic differences among individuals across fishes, insects, nematodes, and microorganisms^17,19,32–37^. In our view, the central challenge is therefore not to establish that individual variation exists or that it has effects on population dynamics, but to directly connect phenotypic differences among individuals to the interactions through which those effects emerge at the population and community levels^38,39^. As we show here, doing so requires observing individual phenotypes, interaction outcomes, and changing population dynamics together within the same system. Here, in a simplified predator-prey system with readily observable phenotypic plasticity, continuous tracking allowed us to make this connection.

The phenotypic variation underlying the observed responses arose within clonal predator populations through reversible phenotypic plasticity rather than genetic change, which has so far been the predominant focus of eco-evolutionary studies^40,41^. While *T. vorax* was chosen as a model organism specifically for its easily observed phenotypic plasticity, reversible predatory phenotypes are common among predators, and the results reported here may therefore apply more broadly. Indeed, inducible predatory phenotypes are widespread in organisms ranging from ciliates^42^, through salamander larvae^43^, to nematodes^44^. A particularly relevant example is the recently described ciliate *Euplotes gigatrox*, which, like *T. vorax*, transforms into giant predatory cells, although these are cannibalistic and form in response to starvation^45^. Although we did not detect a strong prey-side response in *T. thermophila*, prey in other predator-prey systems have similarly been shown to express inducible morphological and behavioral defenses that alter their interactions with predators^7,42,46,47^. The approach developed here could be applied to study the effects of inducible plasticity on either side of the predator-prey interaction, including systems in which predator and prey respond to each other.

In our experiments, functionally relevant variation among predators extended beyond the long-recognized microstome-macrostome dimorphism of *T. vorax*^20–22,24^. We summarized this variation through predation propensity as a composite of predator size, shape, swimming speed, and angular velocity. Similar composite phenotypic descriptions are increasingly used to quantify morphological and behavioral variation across microorganisms and animals^17,19,48–52^. Unlike representations based solely on the statistical structure of phenotype, however, predation propensity is anchored to prey capture as a specific ecological outcome, and as such it resembles a composite performance trait^5^. While the traits predicting capture and their relative importance are specific to *T. vorax*, the approach of defining a phenotypic axis by the outcome of an interaction should extend to any system in which those outcomes are directly observable. In systems with more than one prey type, the same approach would yield a separate composite trait for each prey, together spanning a performance space in which predators can be positioned relative to every prey they encounter.

Rather than being a stable property of individual predators, predation propensity was continually reshaped within individuals, from transient changes following prey capture to slower changes associated with morphological remodeling. One of the clearest ecological consequences of this temporal variation emerged immediately after feeding. Following prey capture, predators entered an approximately 18-minute refractory period during which they remained nearly immobile and captured no additional prey. Comparable digestion periods have been measured in ciliates^53,54^, but those measurements were not directly connected to community-level predation. Here, the measured refractory period accounted for the saturation of predation at high prey density^55^, connecting the individual-level measurement to community-level dynamics.

Together with encounter and capture rate estimates, the individual-level parameters enabled a bottom-up reconstruction of the functional response that transferred consistently across replicate communities. The numerical response, however, was reconstructed with lower accuracy and transferred less consistently. This difference is perhaps expected because more intermediate processes connect prey ingestion to cell division than connect an encounter to prey capture. Digestion, assimilation, biomass yield, resource allocation, and prior prey availability can all influence how consumption translates into growth^28,56–60^. In our system, this complexity was further increased by saprophytic growth of *T. vorax* on dissolved nutrients as well as possible transgenerational effects. The asymmetry between functional and numerical responses may extend beyond the specific system studied here. While functional responses have been measured for thousands of consumer-resource pairs^61^, numerical responses remain among the least characterized quantities in predator-prey ecology^62^. This broader disparity is consistent with the idea that numerical responses are inherently more difficult to capture and predict from individual feeding events. Extending long-term tracking across systems and measuring physiological state could improve our ability to reconstruct numerical responses and resolve the processes linking consumption to growth.

The resolution achieved here was possible because we used a deliberately simple system: two species in closed, spatially homogeneous communities. However, the same features also limited the range of observed dynamics. Rather than sustained coexistence or recurrent predator-prey oscillations, communities followed a single trajectory of prey expansion, predator growth, and eventual prey extinction. More persistent predator-prey dynamics may require features absent here, including continued resource or prey replenishment and spatial structure^13,14,63^. Both could, in principle, be incorporated through controlled perfusion and spatially structured chambers while retaining continuous observation of individual interactions. As automated imaging, tracking, and image-based phenotyping continue to improve^64–66^, event-resolved tracking over even longer timescales should become feasible in increasingly complex communities and, ultimately, in systems where interactions unfold in three dimensions^67,68^. A central challenge in this respect will be to increase ecological complexity without losing the ability to resolve the underlying individual-level processes. This is important because similar population-level patterns can arise from different underlying mechanisms, limiting mechanistic inference from abundance dynamics alone^69,70^. We view this work as a step toward achieving this level of mechanistic resolution in more complex ecological communities.

## MATERIALS AND METHODS

### Organisms and culture conditions

Axenic cultures of *Tetrahymena thermophila* and *Tetrahymena vorax* were obtained from the Culture Collection of Algae and Protozoa (CCAP; stocks 1630/4A and 1630/3C, respectively). All media were prepared in autoclaved water with Proteose Peptone #3 (Sigma-Aldrich) and 30 mg/L EDTA Fe(III) sodium salt (Sigma-Aldrich). Three peptone concentrations were used: P1000 (1 g/L) for stock maintenance, and the diluted media P250 (0.25 g/L) and P500 (0.5 g/L) for the low- and high-nutrient experimental conditions, respectively. The reduced peptone concentration of the experimental media kept cell abundances within a range compatible with optical tracking. Stock cultures were maintained in 10 mL of P1000 and passaged every 14 days by transferring 1 mL into 9 mL of fresh medium, with incubation in the dark at 22.5 °C without agitation. Before each experiment, cultures were acclimated to the experimental medium (P250 or P500) and depleted of residual stock nutrients by two serial 1:10 transfers at seven-day intervals. Cultures were confirmed free of bacterial contamination by plating before each experiment. Experiments were initiated 48 h after the second transfer by combining 1 mL of the *T. thermophila* culture with 9 mL of the *T. vorax* culture, yielding an initial density of 5-20 prey and 1 predator (3-4 in the high-nutrient condition) per 10 µL chamber volume. Co-cultures were incubated for 1 h at 22.5 °C before being loaded into the microfluidic device.

### Microfluidic device fabrication

Molds were fabricated on silicon wafers by standard photolithography. Approximately 4 mL of SU-8 2075 negative photoresist (Kayaku Advanced Materials) was dispensed onto a clean 4-inch silicon wafer (University Wafer) and spin-coated (500 rpm for 10 s, then 1,200 rpm for 30 s) to a thickness of 200 µm. The wafer was soft-baked for 5 min at 65 °C followed by 95 °C for 40 min, aligned with a custom transparency photomask (Fineline Imaging), and exposed to 550 mJ/cm^2^ UV for 15 s. After a post-exposure bake (95 °C, 15 min) and 20 min development in SU-8 developer (Kayaku Advanced Materials), the patterned wafer was silanized with tridecafluoro-1,1,2,2-tetrahydrooctyl trichlorosilane under mild vacuum for 1 h to prevent polydimethylsiloxane (PDMS) adhesion during casting. A single master wafer was used for all devices. Each device was cast as a single layer of PDMS whose defining feature was a 1-mm-thick ring wall enclosing the central circular chamber (8 mm diameter, 200 µm depth; ∼10 µL). PDMS (Sylgard 184, Ellsworth Adhesives) was prepared at a 10:1 (w/w) elastomer-to-curing-agent ratio, degassed under vacuum for 30 min, poured onto the master wafer, and cured at 80 °C for 2 h. Individual chambers were excised with a razor blade, and inlet and outlet ports were created with a 1-mm biopsy punch (Harris). The PDMS block and a 75×50 mm glass slide (Corning; cleaned with isopropanol) were plasma-treated (Harrick) for 15 s and immediately bonded, with the ring wall masked by adhesive tape during treatment to prevent it from bonding irreversibly to the glass. This selective bonding allowed the ring wall to lift under applied positive pressure during loading while maintaining a permanent seal around the outer device perimeter once the pressure was released.

### Sample loading

Before loading, the PDMS device was clamped to the glass slide with binder clips to ensure a stable seal under pressure. To load the microfluidic device, 5 mL of the mixed culture was sampled using a sterile syringe. The syringe was connected to 1/8-inch Tygon tubing (Masterflex) through a sterile three-way Luer valve (Discofix) and attached to the device through a blunt needle. Owing to the relatively large chamber volume, air bubbles occasionally formed during loading. These were removed by applying sustained positive pressure (controlled by the Luer valve) for ∼10 min. Releasing the pressure lowered the wall and resealed the chamber. Because the cultures were dilute and the number of trapped individuals was variable, trapping was monitored under the microscope and the ring wall was repeatedly reopened and resealed until the founding population consisted of 5–20 *T. thermophila* prey and either a single (low-nutrient condition), or three-four (high-nutrient condition) *T. vorax* microstomes.

### Imaging and environmental control

Brightfield illumination was provided by a cool-white LED (6500 K; Luxeon SP-01-W3) driven by a constant-current BuckPuck driver (LuxDrive 3021/3023 series), and collimated using a 50-mm aspheric condenser lens (*f* = 40 mm; ACL5040U-A, Thorlabs). Imaging was performed with a 0.5-1.0× variable-magnification lens (#87-535, Edmund; NA 0.056) set to ∼0.85× magnification. Images were acquired at 12 Hz using a 5-MP monochrome camera (BFS-U3-50S5M-C, FLIR) at 2048×2048 pixel resolution. In two out of the twelve low-nutrient experiments, 10.8 Hz acquisition was used instead. At the given magnification, the 3.45×3.45 µm camera pixels corresponded to 4.0×4.0 µm in the sample plane. Recordings were saved as compressed AVI files (∼4 GB per file; ∼10 min per file). A typical five-day experiment generated ∼3 TB of raw movie data. Three custom-built microscopes were mounted on a shared optical breadboard and operated in parallel. The microscopes were enclosed within a thermally insulated Styrofoam box maintained at 22.5 ± 0.2 °C (mean ± SD) using active feedback control. Temperature regulation was achieved with a linearized thermistor (44204, Omega Engineering) coupled to a custom-built amplifier and a Peltier heating/cooling element (Custom Thermoelectric) controlled via a LabJack USB DAQ (U3-HV, LabJack). Air circulation across the Peltier heat sinks was maintained with fans to ensure spatially uniform temperature distribution.

### Software and hardware

All image processing, cell tracking, and downstream statistical analyses were performed in MATLAB (R2023b; MathWorks). Segmentation and tracking were performed on a single Dell Precision 5820 Tower workstation (Dell Technologies). The workstation was configured with a 14-core Intel Core i9-10940X processor (3.3 GHz base, 4.8 GHz turbo; 28 threads, 19.25 MB cache), 256 GB of DDR4 memory (8×32 GB modules at 2,933 MT/s), and an NVIDIA Quadro P1000 GPU (4 GB), running Ubuntu Linux.

### Chamber homogeneity

To minimize changes in chamber geometry from PDMS dehydration, Bristol freshwater medium (2.94 mM NaNO₃, 0.17 mM CaCl₂·2H₂O, 0.30 mM MgSO₄·7H₂O, 0.43 mM K₂HPO₄, 1.29 mM KH₂PO₄, 0.43 mM NaCl; pH 7.0-7.2) was continuously perfused through the outer channel surrounding the central chamber at 1 mL/h, driven by a 12 V peristaltic pump (Kamoer) under Arduino Motor Shield Rev3 control. The central chamber itself was not perfused and remained chemically isolated throughout the experiment. Isolation was verified in separate control experiments by perfusing 0.2% (w/v) methylene blue through the outer channel and monitoring intensity within the central chamber. No detectable change in chamber brightness occurred over five days, confirming that solutes did not cross from the outer channel into the central chamber. Although impermeable to cells and solutes, the chamber exchanged dissolved gases through the gas-permeable PDMS top surface, preventing oxygen limitation. Consistent with this, prey-only control chambers maintained actively swimming *T. thermophila* populations (∼400 cells per chamber in the high-nutrient condition) throughout the five-day experimental period.

### Image preprocessing and segmentation

All movies were processed using a custom MATLAB pipeline operating frame-by-frame. Raw frames were converted to 8-bit grayscale images and masked to retain only pixels within the circular microfluidic chamber. For each movie, a background image was computed as the pixelwise median of the first frames of up to 12 neighboring movie files sampled over time in 10 min intervals. Frames were background-corrected by subtracting each frame from the background and clipping negative values to zero. A 50-pixel-wide annulus (∼200 µm) adjacent to the wall was treated as a boundary region with more lenient filtering so that partially occluded cells were retained. Each frame was band-pass filtered with a difference-of-Gaussians filter (*σ*₁ = 1 px, *σ*₂ = 20 px), and candidate boundaries were detected with the Canny edge detector (hysteresis threshold 0.04). Edge components with a convex area above 10,000 px were discarded and the remaining components were converted to filled objects by their convex hulls. Objects were then filtered according to their position in the chamber, which was divided into an 80 µm annulus along the chamber wall (boundary region) and the remaining interior (bulk). In the bulk, objects were kept if their mean intensity was ≥20 and their area was 20-2,000 px. In the boundary region, only a minimum-size criterion (≥5 px) was applied. For each object, centroid position, major and minor axis lengths, projected area, mean intensity, and orientation were extracted with the MATLAB `regionprops` function.

### Multi-object tracking and trajectory stitching

Cells were tracked with a Gaussian Mixture Probability Hypothesis Density (GM-PHD) filter^71^ whose output was passed to a global Viterbi track-linking step, following Magnusson & Jaldén^72^ for the velocity-aware GM-PHD formulation and Magnusson et al.^73^ for the linking algorithm. The GM-PHD filter estimates the distribution of multiple targets over time as a mixture of weighted Gaussian components, where each Gaussian represents a possible microbial state. The state vector for each tracked microbe was defined as ***s*** = (*x*, *y*, *v_x_*, *v_y_*, *A*, *I*), where (*x*, *y*) are spatial coordinates, (*v_x_*, *v_y_*) represent velocity components, *A* is the projected area, and *I* is the optical intensity. The system dynamics followed a constant-velocity motion model, with state-transition matrix ***F***, and the process noise modeled by the covariance matrix ***Q***, which specifies noise components for position, velocity, projected area, and intensity. The observation model was defined by the measurement matrix ***H***, which mapped the state space to the measured position, projected area, and intensity, while velocity remained latent. The measurement noise covariance matrix ***R*** accounted for uncertainties in detection. At each time step, the GM-PHD filter estimated the future states of existing microbes, incorporated new observations, and updated the distribution by assigning weights to each Gaussian component based on detection likelihoods. A survival probability (*pS*) modeled the persistence of microbes over time, while a detection probability (*pD*) modeled the likelihood of each microbe being observed. The appearance of new microbes was modeled by a birth intensity function *γ*, while false positives were accounted for by a clutter intensity parameter *κ*. To prevent computational explosion, components with low weights were pruned, and those with similar means and covariances were merged. The parameters used for tracking (**Table S1**) were estimated from an analysis of tracks in a regime with sparse microbial populations, where individual trajectories could be resolved without ambiguity. The tracking algorithm remained robust across a wide range of tested parameter values.

**Table S1:**
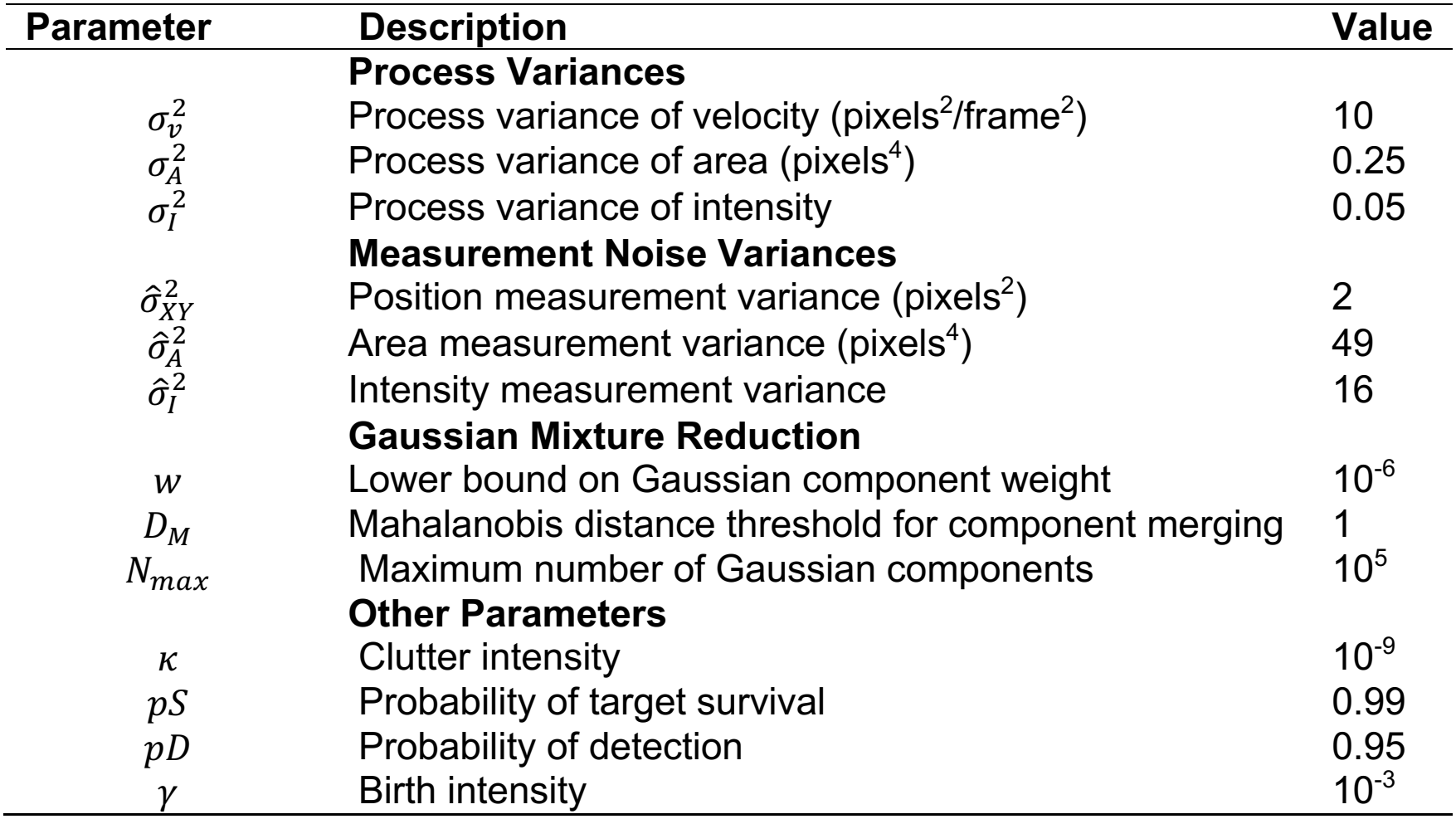
Values of the GM-PHD filter parameters used for multi-object tracking.

| **Parameter** | **Description** | **Value** |
|---|---|---|
|  | **Process Variances** |  |
| *σ*<sub>*v*</sub><sup>2</sup> | Process variance of velocity (pixels<sup>2</sup>/frame<sup>2</sup>) | 10 |
| *σ*<sub>*A*</sub><sup>2</sup> | Process variance of area (pixels<sup>4</sup>) | 0.25 |
| *σ*<sub>*I*</sub><sup>2</sup> | Process variance of intensity | 0.05 |
|  | **Measurement Noise Variances** |  |
| *σ̂*<sub>*XY*</sub><sup>2</sup> | Position measurement variance (pixels<sup>2</sup>) | 2 |
| *σ̂*<sub>*A*</sub><sup>2</sup> | Area measurement variance (pixels<sup>4</sup>) | 49 |
| *σ̂*<sub>*I*</sub><sup>2</sup> | Intensity measurement variance | 16 |
|  | **Gaussian Mixture Reduction** |  |
| *w* | Lower bound on Gaussian component weight | 10<sup>-6</sup> |
| *D*<sub>*M*</sub> | Mahalanobis distance threshold for component merging | 1 |
| *N*<sub>*max*</sub> | Maximum number of Gaussian components | 10<sup>5</sup> |
|  | **Other Parameters** |  |
| *κ* | Clutter intensity | 10<sup>-9</sup> |
| *pS* | Probability of target survival | 0.99 |
| *pD* | Probability of detection | 0.95 |
| *γ* | Birth intensity | 10<sup>-3</sup> |

The GM-PHD filter estimates per-frame states but does not by itself yield continuous tracks. Continuous tracks were obtained by the Viterbi step, which recovers the globally most probable set of tracks by dynamic programming^73^. The original implementation natively detects cell divisions and deaths during linking, but this proved unreliable here due to frequent cell crossings and disappearances. Predations and divisions were instead identified after track reconstruction. Because each experiment exceeded 10^6^ frames, tracks were built within individual ∼10-min movie files and then stitched across the full recording by solving a global linear-assignment problem^74,75^, with a gap-closing cost that combined endpoint spatial separation, temporal gap, and area and intensity similarity. Residual linking errors in *T. vorax* were identified from area and intensity time series and corrected manually. No manual correction was applied to the trajectories of the more numerous and morphologically uniform *T. thermophila*.

### Event detection

Division, predation, and lysis events were detected using custom algorithms operating on morphological and spatiotemporal features of fully reconstructed trajectories. A *T. thermophila* division was flagged when a new prey track appeared next to a co-occurring prey track that persisted both before and after the appearance and whose pre-event area exceeded that of both cells by a factor of ≥1.25. Spatial proximity was checked by requiring the daughters to lie within 200 µm of a co-occurring cell during a 3-frame lookback window. *T. vorax* divisions were detected analogously. Predation events were identified as instances in which a prey cell disappeared from tracking while a predator cell was in close spatial proximity (200 µm within a 3-frame lookback window). Spontaneous cell death (lysis) was detected as the disappearance of a tracked cell that was not attributed to predation. For a candidate lysis event, the disappearing cell was required to have an area below 900 µm^2^ and a swimming speed below 3 µm·s^-1^. To exclude disappearances due to occlusions, the disappearing cell was required to be spatially isolated, such that no other cell was present within 500 µm during a two-second window centered on the disappearance. The rate of false-positive detections was estimated through manual validation of randomly sampled events, stratified by event type (prey division, predator division, and predation) and pooled across replicates, with 100 events per type in the low-nutrient condition and 50 events per type in the high-nutrient condition. Each entry of a prey centroid into a 100-µm-radius disc centered on a predator was counted as an encounter.

### Trait quantification

Cell size (projected area, *A*) was measured using the MATLAB `regionprops` function, whereas eccentricity (*E*) was computed from the major and minor axis lengths returned by `regionprops` as 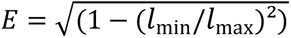. At each frame *j*, the kinematic traits were computed from the centroid positions ***x***(*j*) = (*x*(*j*), *y*(*j*)), sampled at Δ*t*. The central-difference displacement Δ***x***(*j*) = ***x***(*j* + 1) − ***x***(*j* − 1) was first calculated at each frame, and the translational swimming speed and heading were obtained as its magnitude and direction: *v*(*j*) = ‖Δ***x***(*j*)‖/(2Δ*t*) and *θ*(*j*) = atan2([*Δ**x***(*j*)]*_y_*, [Δ***x***(*j*)]*_x_*). The angular velocity was then calculated as the frame-to-frame change in heading, *ω*(*j*) = wrap[*θ*(*j* + 1) − *θ*(*j*)]/Δ*t*, where wrap[·] denotes wrapping to [−*π*, *π*). Speeds are thus in µm·s^-1^ and angular velocities in rad·s^-1^. To suppress frame-level noise, trait values were averaged across valid frames within two-minute (120 s) segments, where valid frames were those in which the cell lay in the chamber bulk, *i.e.*, outside the outer 80 µm annulus adjacent to the wall. Each cell *i* at time segment *t* was thus described by the four-dimensional vector ***p***(*i*, *t*) = (*A*, *E*, *v*, *ω*)^T^, the basic unit of analysis. Optical intensity was tracked as a fifth variable and served two purposes: improving track continuity, particularly through cell-cell crossings, and, together with area and eccentricity, classifying species. Because intensity differed mostly between species but varied less within them, it carried no phenotypic information and did not enter the downstream phenotypic analysis.

### Species and morphotype classification

Species classification used a support vector machine (SVM) trained on three morphological features (projected area, mean optical intensity, and eccentricity) with training data drawn from single-species control experiments (*T. thermophila*-only and *T. vorax*-only chambers). The trained SVM classified every detected cell in the co-culture experiments as prey (*T. thermophila*) or predator (*T. vorax*). Non-biological particles and debris were removed as clutter by a dual threshold on per-track mean area (< 800 µm^2^) and mean swimming speed (<5 µm·s^-1^). Within the predator population, microstome and macrostome morphotypes were classified with a Gaussian mixture model (GMM) fitted to log-transformed projected area and eccentricity. The GMM was trained on observations pooled across all replicates, restricted to high-occupancy segments (>75% of frames in the bulk). A 15-component GMM with full covariance matrices was fitted with 10 random restarts. The 15 components were merged into two morphotype clusters by k-means clustering along the log-cell-size axis. Each cell segment was then classified as a macrostome if its posterior probability of belonging to the macrostome cluster was at least 0.50. Otherwise, it was classified as a microstome.

### Demographic and interaction rate estimation and statistical analyses

Event rates were estimated from the timestamps of events detected in each replicate *k* by first calculating the event density at time *t* using a Gaussian kernel density estimator: 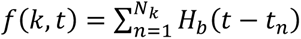, where *N_k_* is the number of events in replicate *k*, *t_n_* is the timestamp of the *n*-th event, and *H_b_*(*u*) is the Gaussian kernel with bandwidth *b*. To obtain per-capita rates, event densities were normalized by predator and prey abundances smoothed with a Gaussian kernel and interpolated on a common time grid of 400 points. To suppress fluctuations from noisy detections, time points at which prey abundance fell below 5 cells were masked. The per-capita rates were then defined as *q*(*k*, *t*) = *f*_Cap_(*k*, *t*)/*N*_Pred_(*k*, *t*) for the predation rate, *g*(*k*, *t*) = *f*_PredDiv_(*k*, *t*)/*N*_Pred_(*k*, *t*) for the predator division rate, and analogously for the prey division rate. Bandwidths were selected by Silverman’s rule of thumb^76^ for a Gaussian kernel, computed for each replicate event stream as *b̂* = 0.9 · min(*σ_t_*, IQR*_t_*/1.34) · *N*^(–1/5)^, where *σ_t_* and IQR*_t_* are the standard deviation and interquartile range of the event times and *N* is the number of events. Taking the median of the per-replicate estimates, we used fixed bandwidths of 6 h for prey divisions and predation events and a larger *b* = 12 h for the less frequent predator divisions. All reported results were qualitatively consistent across bandwidths within ±50% of these values.

### Predation propensity estimation

Predation propensity was modeled by logistic regression, with the predation outcome *Y*(*i*, *j*, *t*) ∈ {0,1} of an encounter between predator *i* and prey *j* at time *t* as the binary response and the corresponding trait vectors ***p***(*i*, *t*) and ***p***(*j*, *t*) as continuous predictors. For each encounter, the four trait values were extracted from a two-minute segment ending at the anchor frame, *i.e.*, the frame at which the prey was last detected for captures, or the closest-approach frame for unsuccessful encounters. Only windows in which at least 50% of frames fell in the chamber bulk were retained for fitting. Cell size and linear speed were log-transformed, and angular velocity was converted to its absolute value. Predator traits were standardized using the means and standard deviations of the globally pooled predator population, whereas prey traits were standardized using the corresponding globally pooled prey population. For each replicate, three logistic models were fitted by maximum likelihood:

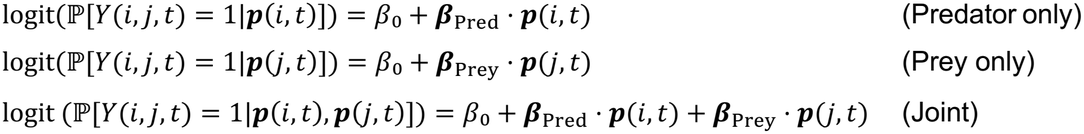

Trait coefficients were estimated per replicate, and across-replicate means were calculated with 95% confidence intervals assuming a *t*-distribution. The relative contributions of predator and prey traits to capture were assessed by nested likelihood-ratio tests on the change in deviance: the gain from adding predator traits was Δ*D*_Pred_ = *D*_Prey_ − *D*_Joint_, and the corresponding gain from adding prey traits was Δ*D*_Prey_ = *D*_Pred_ − *D*_Joint_. To place the two blocks on a common scale, each gain was expressed as a McFadden pseudo-*R*^2^, Δ*R*^2^_Pred_ = Δ*D*_Pred_/*D*₀ and Δ*R*^2^_Prey_ = Δ*D*_Prey_/*D*₀, where *D*₀ is the deviance of the intercept-only model.

Predation propensity was calculated from the predator-only model as its linear predictor, evaluated at each cell’s trait vector after the same standardization used for fitting:

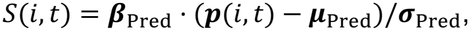

where ***β***_Pred_ are the across-replicate-averaged predator-only coefficients, ***μ***_Pred_ is the global predator-trait mean, and ***σ***_Pred_ is the global predator-trait standard deviation. By construction, *S* is zero for a cell at the globally pooled mean predator phenotype and increases monotonically with the log-odds of capture.

### Lineage reconstruction and lifetime statistics

The total number of prey captured by each predator was the count of predation events attributed to it over its lifetime, and division status (dividing vs non-dividing) was set by whether a division event terminated the cell’s track. For cell-cycle-resolved trait dynamics, the lifetime of each predator *i* was normalized to [0,1] as *u*(*i*, *t*) = (*t* − *t*_birth_(*i*))/(*t*_division_(*i*) − *t*_birth_(*i*)), with *u* = 0 at birth and *u* = 1 at division. Traits were then binned into 500 equally spaced bins in *u*. Community-level trends were obtained by averaging across cells within each bin. Peri-predation trait dynamics were computed by aligning frame-level traits to each predation event (the last frame in which the prey was detected with finite area). For the predator in each event, projected area, eccentricity, speed, and angular velocity were taken from a ±30 min window centered on the event. Area and speed were averaged geometrically, whereas eccentricity and angular velocity were averaged arithmetically. Each per-event profile was then smoothed with a Gaussian kernel (*σ* = 0.1 bin) before averaging.

### Time-to-division analysis

Division timing was analyzed with the Kaplan-Meier estimator (**Figure S5D**; **Figure S6A**). Each predator cell contributed a single observation. Time was measured from the cell’s first segment, and the event was division, timed to the dividing cell’s last tracked segment. Cells not observed to divide were right-censored at their last segment. Cells whose birth was not observed, including each replicate’s founding predator, were retained. For these cells, the time origin was first observation rather than birth, so their age was underestimated.

### Encounter and capture rate estimation

For each predator cell *i*, we accumulated the total encounter count *N*_Enc_(*i*) and calculated the prey exposure *Φ*(*i*) = ∫ *N*_Prey_(*t*)*dt* (in prey-days), the time integral of prey abundance over the lifetime of cell *i*.

Encounters were modeled as Poisson counts with a log-exposure offset:

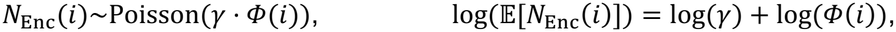

where γ is the encounter rate per unit prey exposure, in encounters per prey·day.

Captures were modeled as Poisson counts of realized predation events accumulated over encounters, with a log-encounter offset:

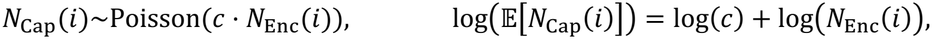

where *c* is the average capture efficiency, *i.e.*, the expected number of captures per encounter.

The effect of predation propensity on each step was tested by adding each cell’s lifetime propensity *S*(*i*) = ⟨S(i, t)⟩ₜ as a covariate to the Poisson model (retaining the log-exposure or log-encounter offset) and refitting within each replicate: 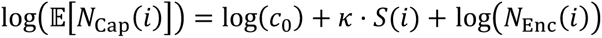, where *κ* is the change in log capture efficiency per unit of predation propensity and *c*₀ is the capture efficiency of a predator at the mean phenotype (*S* = 0). The resulting log-rate-ratio coefficients were combined across replicates in a one-sample *t*-test (*H*₀: no propensity effect), and effects are reported as rate ratios per standard deviation of predation propensity.

### Division hazard and conversion efficiency estimation

Division was modeled as a constant additive hazard, the single-cell analog of the linear numerical response^4,27^: each predator cell divides at a baseline rate *λ*₀ (divisions per day), and every captured prey adds a fixed increment *ε* (divisions per captured prey) to its cumulative division hazard. For a cell observed for a time at risk *L*(*i*) (days, from birth to division or last observation) during which it captured *N*_Cap_(*i*) prey, the expected number of divisions is given by:

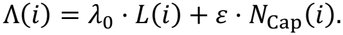

Dividing by the time at risk gives the per-cell division rate: *λ*(*i*) = **Λ**(*i*)/*L*(*i*) = *λ*₀ + *ε* · *N*_Cap_(*i*)/*L*(*i*), *i.e.*, a linear function of per-cell capture rate. This is the form plotted in **Figure 5D** and carried into the population numerical response (**Figure 6B**).

To estimate *λ*₀ and *ε*, each predator cell contributed its observed division status *D*(*i*) (1 if the cell divided within the observation window, 0 otherwise), its time at risk *L*(*i*), and its prey captured *N*_Cap_(*i*). The parameters *λ*₀ and *ε* were obtained by fitting *D*(*i*)∼Poisson(**Λ**(*i*)) as an identity-link Poisson regression without an intercept, with *D*(*i*) as the response and *L*(*i*) and *N*_Cap_(*i*) as the two predictors.

### Functional-response reconstruction

The per-predator functional response was reconstructed from the individual-level parameters without fitting to the abundance data. Following Holling^55^, the per-predator predation rate is the Type II form

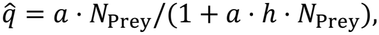

where the average attack rate *a* = *γ* · *c* is the product of the encounter rate and the average capture efficiency, and *h* is the handling time from the single-cell peri-predation response (the post-capture recovery time of the predation propensity). The observed rate for comparison was computed per replicate and per time window as the predation-event KDE (**Figure 2**) divided by the Gaussian-smoothed predator abundance (*σ* = 6 h), interpolated onto a common 400-point grid and subsampled at a 9-h stride.

Predation propensity enters through the capture step alone. For each predator *i* present at time *t*, capture efficiency and attack rate were: c(*i*, *t*) = *c*_0_*e**^κ^**^S^*^(*i*,*t*)^, and a(*i*, *t*) = *γ*c(*i*, *t*), respectively, where *c*_0_ is the capture efficiency of a cell with zero predation propensity. The phenotype-dependent per-predator functional response was obtained by evaluating the Type II response for every predator: *q̂*(*i*, *t*) = *a_i_* · *N*_Prey_(*t*)/(1 + *a_i_* · *h* · *N*_Prey_(*t*)), and averaging across predators present at the given time.

Three responses, (i) Type I (*q̂* = *a* · *N*_Prey_), (ii) Type II (*q̂* = *a* · *N*_Prey_/(1 + *a* · *h* · *N*_Prey_)), and (iii) the phenotype-dependent Type II response defined above, were each scored by the rate-level coefficient of determination *R*^2^ = 1 − *SS*_Res_/*SS*_Tot_ evaluated on the observed windows.

#### Numerical-response reconstruction

The predator numerical response was reconstructed as a linear conversion of realized predation into division,

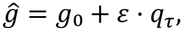

where *ε* is the conversion efficiency (divisions per prey), *g*_0_ is the prey-independent division rate, and 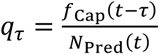 is the per-predator predation rate in which only the predations are lagged by the conversion delay *τ*. The slope *ε* ≈ 0.046 prey^-1^ and the baseline growth *g*_0_ = *λ*_0_ = 0.31 day^-1^ were taken from the single-cell additive-hazard fit (**Figure 5D**), while the delay *τ* ≈ 12 h was estimated as the median interval between a capture and the cell’s subsequent division (**Figure 4C**). The lagged per-predator predation rate and the observed per-capita division rate were pooled across replicates using the same 9-h windowing, and the response was scored by the rate-level *R*^2^ against the observed division rate.

#### Variance decomposition and out-of-sample validation

The relative contributions of the parameters to the per-predator predation rate were quantified by a sequential decomposition of the rate-level variance across the pooled replicate-by-time windows. For the observed per-predator predation rate *q* and prey abundance *N*_Prey_ in each window, we evaluated the three functional response estimates *q̂* and scored each by the rate-level coefficient of determination defined above. Because the three response estimates are nested, each adding one parameter, the increase in *R*^2^ isolates the variance explained by that quantity. The twelve low-nutrient replicates were split into all 924 balanced partitions of six training and six held-out replicates. For each partition, the cellular parameters (the encounter rate *γ*, capture efficiency *c*, handling time *h*, the trait coefficients *β*, the propensity-modulation slope *κ*, the conversion efficiency *ε*, the conversion delay *τ*, and the baseline division rate *g*₀) were all re-estimated from the training replicates. The resulting parameters were then used to estimate the functional (Type II + propensity) and numerical responses on the six held-out replicates, and the held-out *R*^2^ values were calculated.

## ACKNOWLEDGMENTS

I thank Zak Frentz, Pablo Sartori, BingKan Xue, Riccardo Rao, John Chuang, David Jordan, and Yuichi Wakamoto for helpful discussions and ideas. I thank Bruce Levin and Calin Guet for their advice that helped guide this research. I am especially grateful to Sanja Vickovic for her support and encouragement, and above all to Stanislas Leibler for the material and institutional support, guidance, and valuable scientific feedback. M.P. was supported by a Life Sciences Research Foundation fellowship funded by the Simons Foundation, and was a fellow of the Wissenschaftskolleg zu Berlin.

## AUTHOR CONTRIBUTIONS

M.P. conceived the study, designed and built the imaging instrumentation, developed the tracking and analysis pipeline, performed the experiments, analyzed the data, and wrote the manuscript.

## DATA AVAILABILITY

The processed data supporting this study, including single-cell trait time series, division, predation, and encounter event tables, reconstructed predator lineages, and the source data underlying all main and supplementary figures, are available from the corresponding author upon request. Raw imaging data are archived at The Rockefeller University and are available from the corresponding author upon reasonable request, subject to practical storage and transfer constraints.

## CODE AVAILABILITY

The custom MATLAB code used for image processing, segmentation, multi-object tracking, trajectory stitching, event detection, downstream analysis, and figure generation is available from the corresponding author upon request. The code was developed and tested in MATLAB R2023b. The code package includes third-party components redistributed under their original licenses: the GM-PHD filter and Viterbi track-linking routines are a modified subset of the Baxter Algorithms (K. E. G. Magnusson, MIT license), and trajectory stitching uses the lapjv linear-assignment solver (Y. Cao, BSD license).

---

**Figure S1:**
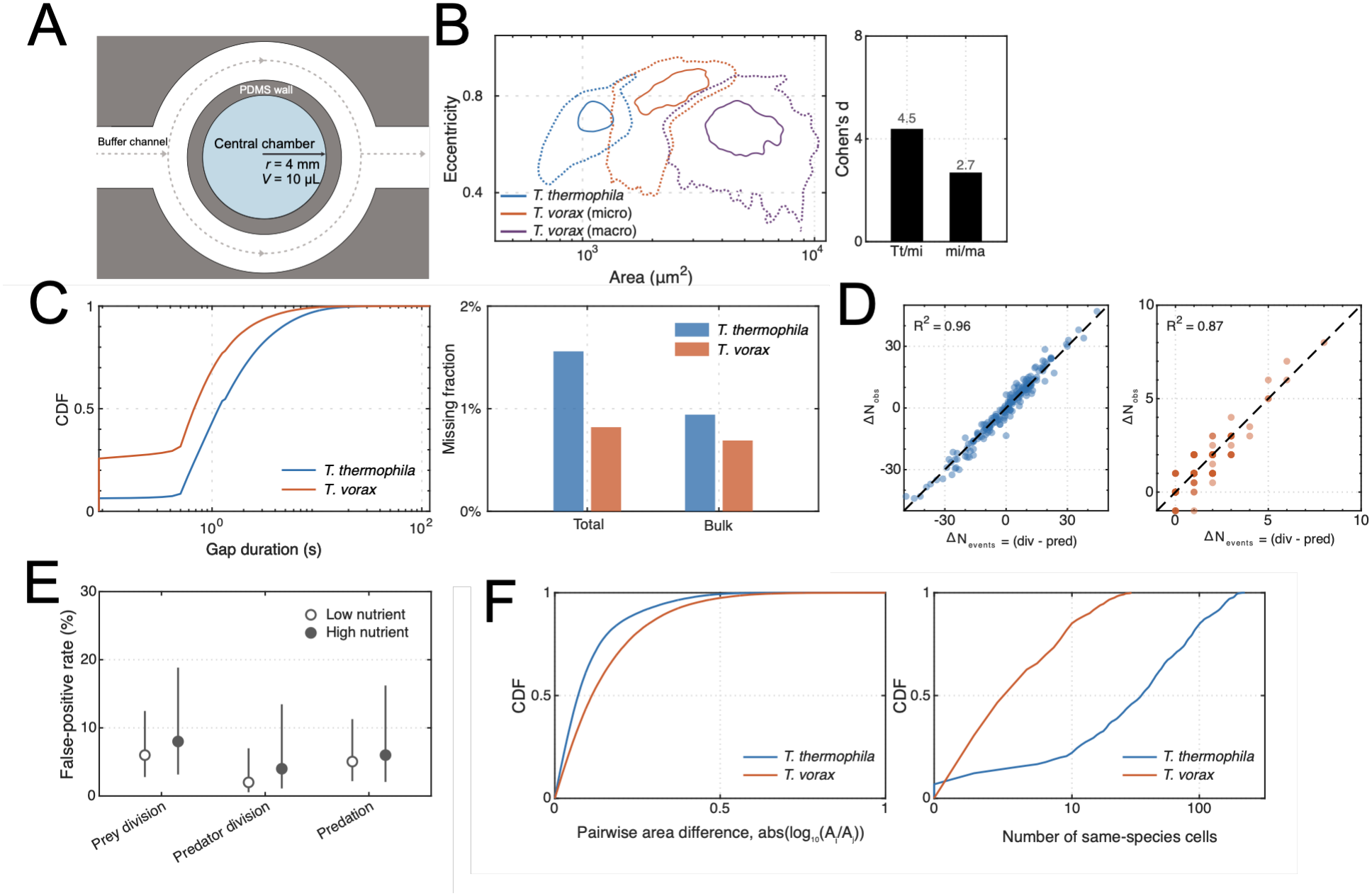
Imaging chamber and validation of automated tracking. **(A) Schematic of the microfluidic chamber:** Top view of the device used to confine predator-prey communities. Cells grow inside the circular chamber (blue) bounded by a PDMS wall (gray). Bristol freshwater medium is perfused through the buffer channel (white) to prevent drying. **(B) Cell-type classification:** Left: Per-class density contours of cell size vs eccentricity for *T. thermophila* (blue), *T. vorax* microstomes (orange), and *T. vorax* macrostomes (purple). Solid and dotted contours enclose 50% and 99% of the kernel density, respectively. Right: Cohen’s *d* on log_10_ (cell size) for the prey vs microstome (Tt/mi) and microstome vs macrostome (mi/ma) separations. **(C) Trajectory completeness:** Left: cumulative distribution of within-trajectory gap durations for *T. thermophila* (blue) and *T. vorax* (orange), where a gap is defined as a contiguous run of missing frames between two consecutive detections. Right: percentage of frames missing across all trajectories (Missing total) vs those missing in the bulk of the chamber (Missing bulk). **(D) Consistency of detected events:** Observed change in cell abundance (Δ*N*_obs_) within non-overlapping 6 h windows plotted against the net count of detected events (divisions minus losses). Each point represents one window from one replicate. Dashed line marks the 1:1 identity. *R*^2^ is calculated relative to the identity line. **(E) False-positive detection rate:** Randomly sampled events were exported and scored manually as true or false events. Points give the proportion scored false for each event type in the low-nutrient (open) and high-nutrient (filled) co-cultures; bars are 95% confidence intervals for a binomial proportion. Sampling was stratified by event type, with 100 events per type in the low-nutrient and 50 per type in the high-nutrient condition, pooled across replicates. **(F) Sources of trajectory ambiguity:** Left: cumulative distribution of pairwise differences in log_10_ (cell size) between co-occurring cells of the same species for *T. thermophila* (blue) and *T. vorax* (orange). Right: cumulative distribution of the per-frame count of co-occurring individuals.

**Figure S2:**
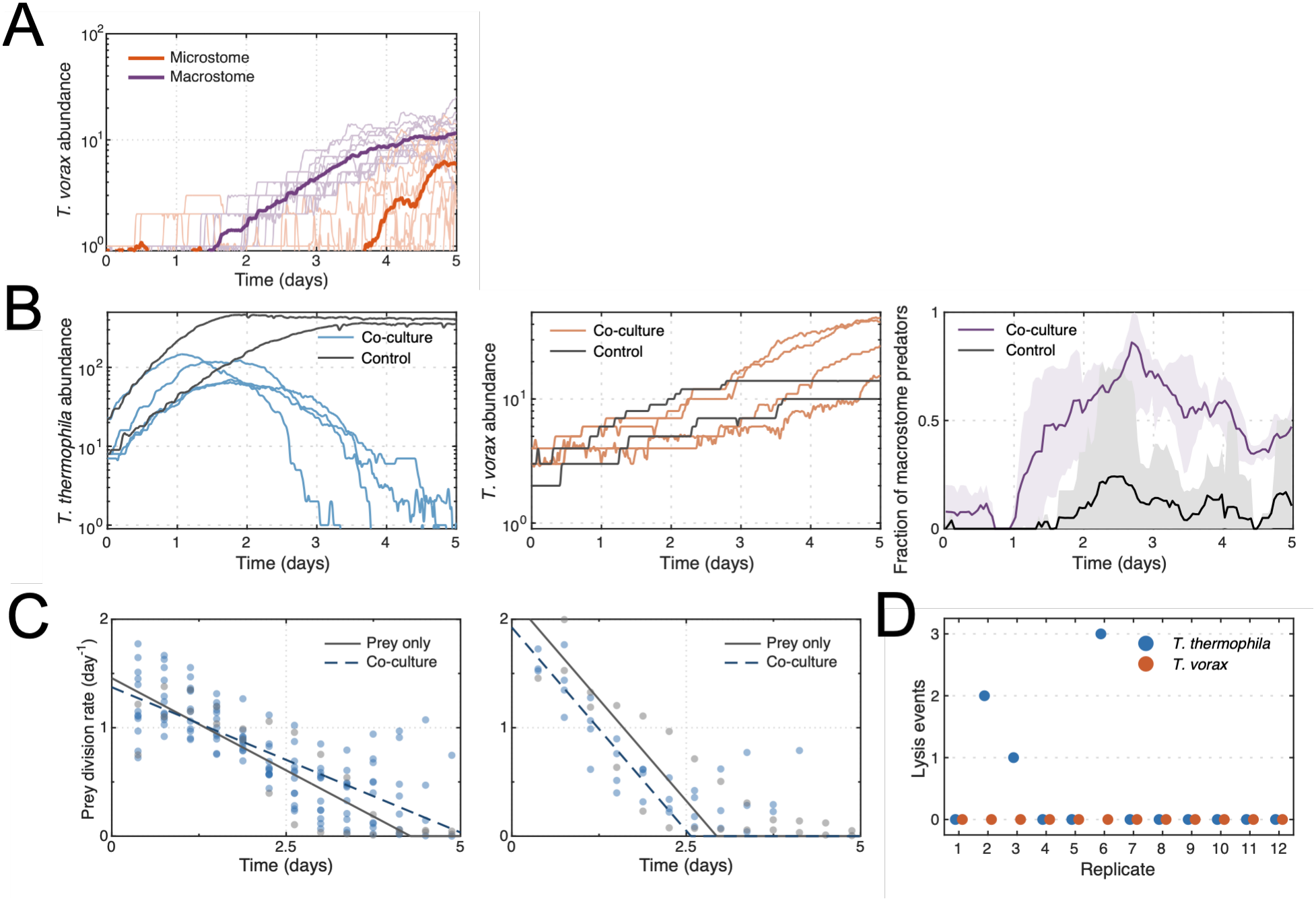
Predator morphotype composition, high-nutrient dynamics, prey growth, and spontaneous cell loss. **(A)** *T. vorax* abundances split by morphotype: Per-replicate abundances of microstomes (orange) and macrostomes (purple). Abundance trajectories were smoothed with a Gaussian kernel (*σ* = 12 min) on a log(1 + *N*) scale and back-transformed. Pale lines show individual replicates (*n* = 12). Bold lines show the cross-replicate means. **(B) Community dynamics in the high-nutrient condition:** From left to right: *T. thermophila* abundance (blue), *T. vorax* abundance (orange), and the fraction of predators that are macrostomes (purple) over the five-day experiment. Colored lines show co-culture replicates (*n* = 4). Dark gray lines show single-species controls (*n* = 2). Abundances were smoothed with a Gaussian kernel (*σ* = 12 min) on a log(1 + *N*) scale and back-transformed. The fraction of predators that are macrostomes was pooled across replicates and bootstrapped to obtain the 95% confidence band. **(C) Fitted decline of prey growth with and without the predator:** Per-capita *T. thermophila* division rate against elapsed time in the low-nutrient (left) and high-nutrient (right) conditions, for co-cultures (blue) and prey-only controls (gray). Points are samples at 9-h intervals. Lines show bilinear fit to the co-cultures (blue dashed) and to the controls (gray solid). Co-culture and control parameter estimates overlapped in both conditions. **(D) Per-replicate spontaneous lysis counts:** Number of detected lysis events for *T. thermophila* (blue) and cannibalism events for *T. vorax* (orange) in each of the 12 co-culture replicates in the low-nutrient condition.

**Figure S3:**
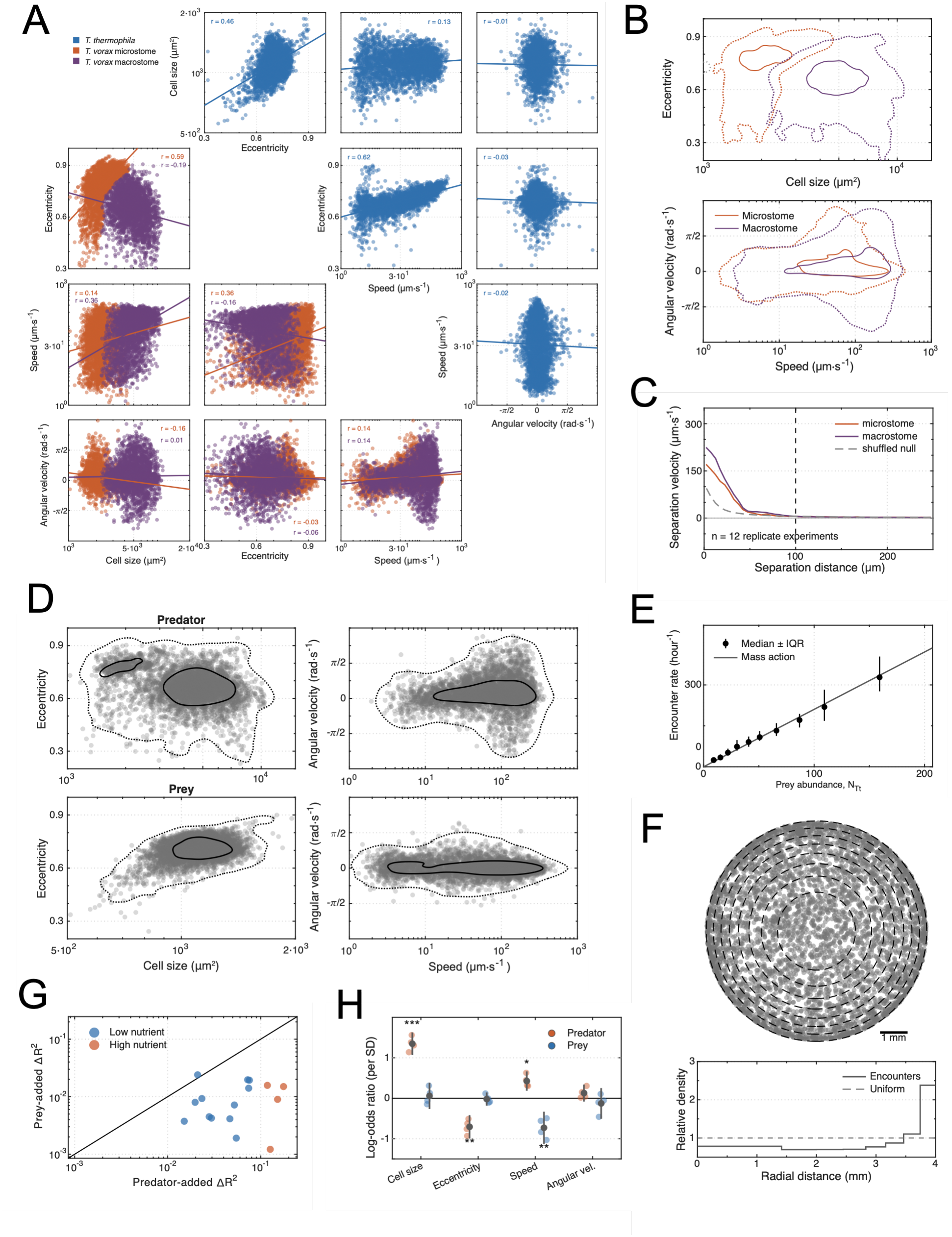
Trait dynamics, trait-space structure, and predator vs prey contributions to capture. **(A) Pairwise trait correlations:** Upper-triangle panels show *T. thermophila* prey (blue). Lower-triangle panels show predator *T. vorax* split by morphotype, with microstomes in orange and macrostomes in purple. Solid lines show ordinary least-squares regressions. *r* values are Pearson correlations. Each point represents a two-minute segment. Up to 3,000 segments per group are plotted. **(B) Trait distributions of *T. vorax* split by morphotype:** Joint distributions of *T. vorax* cells in morphological (cell size vs eccentricity, top) and kinematic (swimming speed vs angular velocity, bottom) trait spaces, with microstomes in orange and macrostomes in purple. Solid and dotted contours enclose 50% and 99% of the kernel density, respectively. The two morphotypes separate in morphology but overlap in kinematics. **(C) Separation velocity vs separation distance:** Mean rate of change of predator-prey separation as a function of separation distance, for predator *T. vorax* split by morphotype, with microstomes in orange and macrostomes in purple. Negative values indicate approach, positive values indicate retreat. The dashed gray line is a time-shuffled null, pairing each predator with prey positions drawn from a different time interval (not co-occurring). Each curve is the across-replicate mean (*n* = 12). **(D) Trait-space distribution of non-predatory encounters:** Pre-encounter phenotypes of predator (top) and prey (bottom) cells engaged in non-predatory encounters, shown as gray points over the background trait distribution. Left panels show cell size against eccentricity. Right panels show swimming speed against angular velocity. Solid and dotted contours enclose 50% and 99% of the kernel density, respectively. 5,000 encounter points are plotted per panel. **(E) Encounter rate vs prey abundance:** Per-predator rate of predator-prey centroid approaches within 100 µm (encounters per predator per hour) as a function of prey abundance, computed per one-hour segment and pooled across replicates. Black markers show the median ± interquartile range within equal-count bins of prey abundance. The black line is a through-origin (mass-action) fit. **(F) Spatial distribution of encounters:** Top, map of pooled non-predatory encounter locations (predator-prey midpoint at closest approach) across the circular chamber (8 mm diameter). Dashed rings mark equal-area radial bins. Bottom, radial profile of relative encounter density against distance from the chamber center. The dashed line marks the uniform expectation. **(G) Per-replicate gain in McFadden pseudo-*R***^2^ **from nested likelihood-ratio tests of the logistic regression:** Each point is one replicate experiment, plotting the increase in pseudo-*R*^2^ (the deviance reduction divided by the model’s null deviance) when prey traits are added to a predator-only model against the corresponding increase when predator traits are added to a prey-only model. Replicates are colored by nutrient condition. The diagonal indicates equal predator vs prey contribution. Points below the diagonal indicate predator traits contribute more. **(H) Standardized coefficients in the high-nutrient condition:** Standardized logistic-regression coefficients for predator (orange) and prey (blue) traits as predictors of capture efficiency, fit to the high-nutrient dataset with the same model as **Figure 3C**. Predator and prey traits were standardized using the means and standard deviations of their respective globally pooled population distributions. Pale points are per-replicate estimates. Dark markers and bars show the across-replicate means and 95% confidence intervals. Significance was assessed by one-sample *t*-tests against zero across replicates.

**Figure S4:**
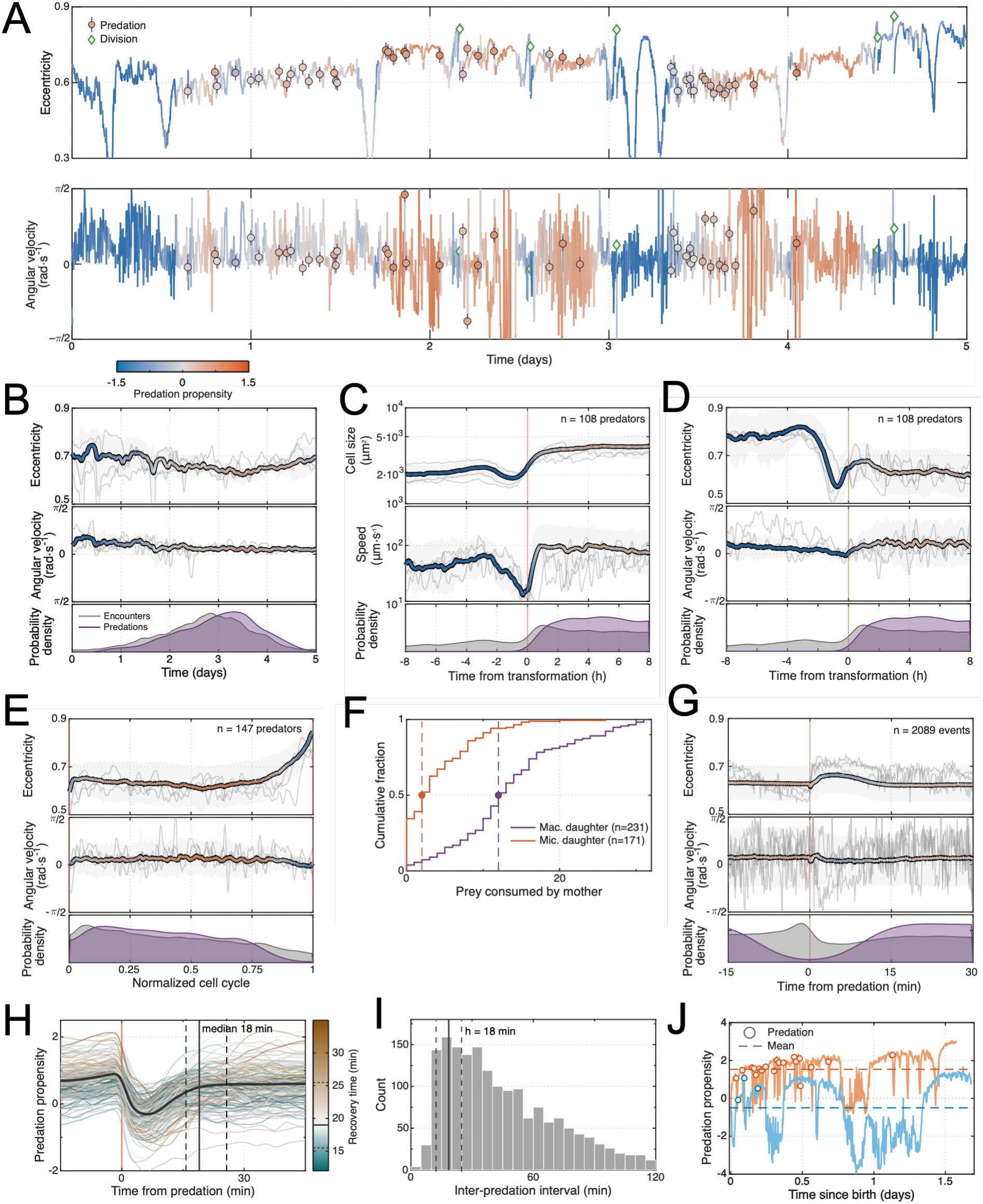
Predation propensity across population, lifetime, and event timescales. **(A)** Representative *T. vorax* lineage, additional traits: Eccentricity (top) and angular velocity (bottom) for the same lineage as in **Figure 4A**, displayed at two-minute segment resolution. Trace color encodes the per-segment predation propensity. Predation events are marked by filled circles colored by their corresponding predation propensity. Green diamonds mark cell divisions. **(B) Community-scale dynamics, additional traits:** Mean eccentricity (top) and angular velocity (middle) of *T. vorax* over the five-day experiment, computed in ∼14-minute bins (500 bins across five days) and averaged across replicates. Each replicate trajectory was Gaussian-smoothed, *σ* ≈ 0.5 h, before averaging. Trace color encodes mean predation propensity. The gray band shows ±1 SD across replicates. Gray lines show three representative replicates. The bottom strip shows pooled kernel density estimates of predation events (purple) and encounters (gray). **(C, D) Trait dynamics aligned to the morphotype switch:** Cell size (top) and swimming speed (middle) as a function of time relative to the microstome-to-macrostome switch, for *T. vorax* cells born as microstomes that subsequently transformed to macrostomes (*n* = 108). Pale lines show three representative cells. The gray band is ±1 SD across cells. The bold line is colored by the average predation propensity. The vertical line marks the switch. Bottom: kernel density of subsequent predation (purple) and encounter (gray) events relative to the switch. (D) is the same as (C) for the additional traits eccentricity (top) and angular velocity (middle) (*n* = 108). **(E) Cell-cycle dynamics, additional traits:** Eccentricity (top) and angular velocity (middle) along the normalized cell cycle (0=birth, 1=division), pooled across *T. vorax* cells born as macrostomes. The bold line is colored by mean predation propensity. The gray band is ±1 SD across cells. Gray lines show three representative cells. Bottom: density of predation (purple) and encounter (gray) events as a function of cell-cycle phase. **(F) Daughter morphotype and maternal prey consumption:** Cumulative distribution of prey captured over the mother’s lifetime, separated by daughter birth morphotype (macrostome daughters, purple, *n* = 231; microstome daughters, orange, *n* = 171). **(G) Predation-aligned dynamics, additional traits:** Eccentricity (top) and angular velocity (middle) of *T. vorax* predators in a window around predation events (*t* = 0), averaged across events. The bold line is colored by mean predation propensity. The gray band is ±1 SD across events. Bottom: density of predation (purple) and encounter (gray) events relative to *t* = 0. **(H) Propensity relaxation after predation:** Predation propensity of *T. vorax* predators aligned to predation events, restricted to cells with at least three valid predation events. Events were first averaged within each cell to obtain one recovery curve per cell. Pale colored lines show individual-cell recovery curves, colored by their estimated recovery time, and the bold line shows the mean across cells. Vertical lines mark the median and interquartile range of individual recovery times; the orange vertical line marks predation. **(I) Inter-predation interval distribution:** Histogram of consecutive inter-predation intervals computed within individual *T. vorax* cells (5-min bins). The black vertical line marks the handling time of 18 min estimated in (H). Dashed lines show the interquartile range. **(J) Predation propensity across lifetime:** Representative trajectories for two *T. vorax* cells with high (orange) and low (blue) predation propensity, plotted against time since birth. Open circles mark predation events and dashed horizontal lines mark the per-cell mean.

**Figure S5:**
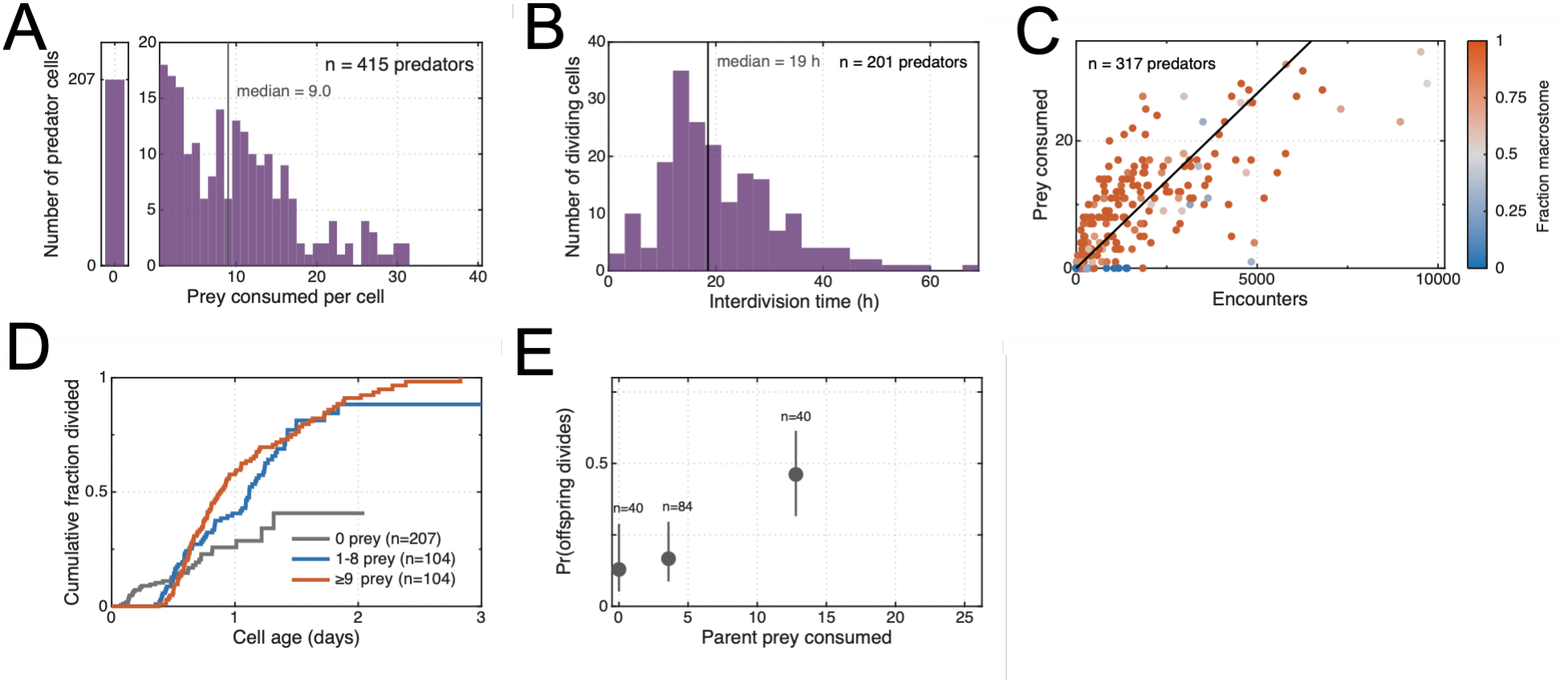
Heterogeneity in lifetime prey capture and predator division. **(A) Distribution of prey captured per predator:** Histogram over all predators. The left bar counts the 207 out of 415 total cells that never captured prey and is drawn on its own count scale. The right histogram shows the 208 cells that captured at least one prey, in unit-width bins. The solid black line marks the median among cells that captured at least one prey. **(B) Distribution of interdivision time across dividing predators:** Histogram in 3 h bins over the *n* = 201 cells (of 415) whose division was observed. Cycle length is measured from a cell’s first observed segment to its division. The solid line marks the median (19 h). **(C) Lifetime prey captured vs encounters, colored by macrostome fraction:** Each point is one cell with non-zero encounters, colored by the fraction of its lifetime during which it was classified as a macrostome. The black line is the capture-per-encounter fit through the origin. **(D) Kaplan-Meier cumulative fraction of cells divided vs cell age (days), stratified by total prey captured:** The Kaplan-Meier estimator accounts for the right-censoring of cells that had not yet divided, so no observation-time threshold is applied. **(E) Offspring division probability vs maternal prey consumption:** Black points show binned division probabilities with 95% confidence intervals and group sizes. Prey captured by the mother: 0, 1-8, or 9+.

**Figure S6:**
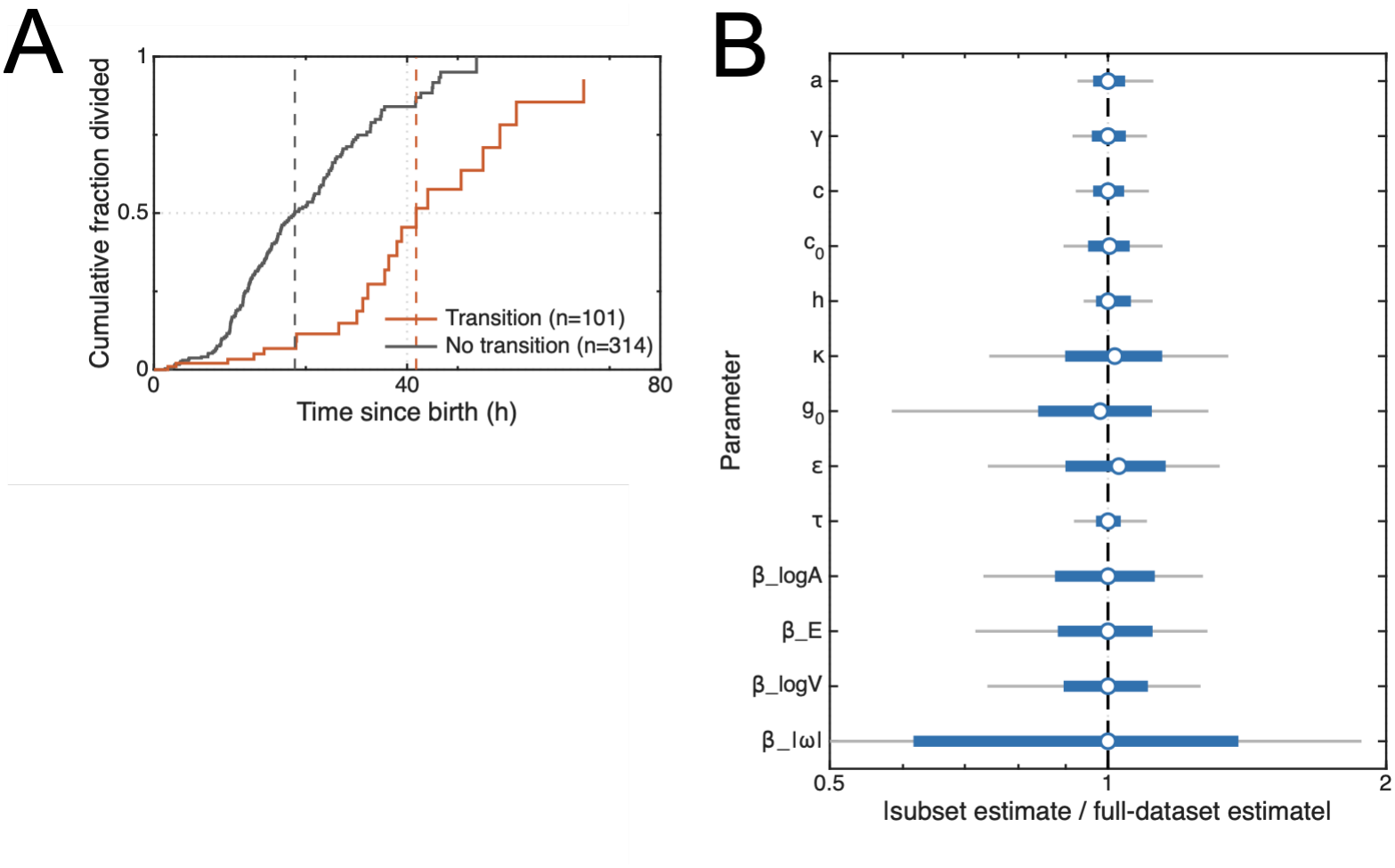
Division timing across the morphotype switch and out-of-sample parameter stability. **(A) Time to division in transitioning and non-transitioning predators:** Kaplan-Meier curves of the cumulative fraction of predator (*T. vorax*) cells divided vs time since birth, comparing cells that transitioned between microstome and macrostome morphotypes during their cycle, defined as spending at least 25% of time in each morphotype (*n* = 101), with cells that remained predominantly in one morphotype (*n* = 314). Dashed lines mark the median. **(B) Out-of-sample parameter stability:** Every individual-level parameter was re-estimated across all 924 balanced partitions of the twelve low-nutrient replicates. The values are shown as the ratio of the six-replicate estimate to the full twelve-replicate estimate. Open circles show the median across partitions, thick bars show the interquartile range, and thin whiskers show the 5th-95th percentile.

**Movie 1: Event-resolved tracking of a closed predator-prey community:** A 60 s segment from a single replicate chamber (8 mm diameter), imaged under transmitted light and shown after background subtraction, played in real time at 12 frames per second. Colored tails trace the preceding 1 s of motion for every tracked cell, with blue and orange corresponding to *T. thermophila* and *T. vorax*, respectively. This movie segment contains the time interval shown in **Figure 1B**. The timestamp indicates elapsed experiment time (HH:MM:SS). Scale bar is 1 mm.

**Movie 2: A non-predatory encounter:** A 28 s segment centered on the closest approach between a macrostome predator (*T. vorax*, orange circle) and a prey cell (*T. thermophila*, blue circle), spanning 8 s before and 20 s after the encounter. The video is played in real time at 12 frames per second. The dotted reference grid has 1 mm spacing. The movie is background-subtracted. The timestamp indicates elapsed experiment time (HH:MM:SS). Scale bar is 100 µm.

**Movie 3: A single predation event:** A 60 s segment centered on one predator (*T. vorax*, orange circle) as it captures a prey cell (*T. thermophila*, blue circle), spanning from 10 s before to 50 s after the predation event. The video is played in real time at 12 frames per second. The dotted reference grid has 1 mm spacing. The movie is background-subtracted. The timestamp indicates elapsed experiment time (HH:MM:SS). Scale bar is 100 µm.

**Movie 4: Switching of a founder predator from microstome to macrostome:** A time-lapse following the founding *T. vorax* cell (orange circle). Continuous tracking was subsampled to produce 60 s of playback at 24 frames per second. Over its cell cycle, the cell enlarges and reshapes as it switches from the saprophytic microstome to the predatory macrostome morphotype. The view is recentered on the cell in each frame and shown after background subtraction. The timestamp indicates elapsed experiment time (HH:MM:SS). Scale bar is 100 µm.

